# Telemetry-calibrated cue counts for animal population density

**DOI:** 10.64898/2026.12.22.776265

**Authors:** Murray G. Efford, John Boulanger, Jesse Whittington

## Abstract

Automatic cameras (‘camera traps’) are often used to survey wide-ranging large mammals. If all individuals can be distinguished by natural marks then spatially explicit capture–recapture methods lead directly to an estimate of population density. Alternatively, if some individuals are marked artificially and others remain unmarked then spatial mark–resight methods apply, so long as the marked sample is selected rigorously. However, spatial mark–resight methods do not strictly apply when sampling is opportunistic, which is commonly the case for the attachment of telemetry devices (radiocollars). The data then comprise telemetry locations and detections on cameras of the marked individuals and counts of unmarked individuals at the same cameras; the goal is to calibrate the counts to estimate density. We develop a fast maximum-likelihood alternative to Bayesian methods that have recently been proposed and suggest several extensions including a method for fast evaluation of study designs. The Bayesian formulation used the cues of collared animals twice, resulting in over-estimation of the sampling variance and excessive coverage of confidence intervals. We provide an analytic expression for the structural overdispersion in Poisson models for counts of unmarked animals that also applies to spatial mark–resight models. The likelihood-based method is applied to a population of grizzly bears (*Ursus arctos*) surveyed in and around Banff National Park in the Canadian Rocky Mountains. Density was estimated to be constant over 2012–2016 at 12.9 bears per 1000 km^2^ (95% CI 10.9–15.2). In simulations the method was robust to selective deployment of radiocollars on animals near the cameras and this resulted in more precise estimates than widespread deployment. Estimates from the count-based method were also robust to unmodelled patchiness of the population. However, the method assumes the collared animals are representative with respect to detectability, which is a weakness when cue rates vary significantly among individuals. The count of unmarked sightings at each camera may be reduced to a binary value. In simulations with highly clustered sightings this improved the coverage of confidence intervals for homogeneous density, but estimates were biased low when the spatial distribution was patchy.

## Introduction

Automatic cameras (‘camera traps’) are used widely for studying populations of elusive large mammals. If individuals can be distinguished from their natural marks then data from an array of cameras is readily analysed for an estimate of population density by the methods of spatially explicit capture–recapture (SECR) (Borchers & Efford, 2008; Royle et al., 2014; Efford, 2025). Examples are the use of stripe patterns in tigers (e.g., Royle et al., 2009) and antler differences in deer (e.g., Chandler et al., 2022). However, many taxa such as *Ursus* species (Morin et al., 2022) lack such marks. Methods exist for estimating population density from unmarked data alone, but the results are often unsatisfactory (Gilbert et al., 2020; Amburgey et al., 2021; Gerber & Gilbert, 2026). A fallback is to pre-mark a sample of animals and use spatial mark–resight methods that include sightings of animals that remain unmarked. Attachment of visible radiocollars is one method of marking commonly applied to bears. Rigorous spatial mark–resight studies require either data on the initial deployment of marks, allowing the spatial distribution of marked animals to be modelled, or strong assumptions about the distribution (e.g., spatial uniformity) (Royle et al., 2014; Efford & Hunter, 2018; Whittington et al., 2018; Murphy et al., 2019). Capture and collaring of bears for telemetry is often opportunistic and selective, which violates this requirement.

The papers of Margenau et al. (2022) and Whittington et al. (2025a) pointed to a way of analysing camera and telemetry data that is not prone to bias from unmodelled deployment of radiocollars. Telemetry data provide detailed information on the activity centre (AC) location of each collared animal. Joint analysis of each animal’s AC location and its pattern of detection or nondetection at cameras allows the parameters of a spatial detection process (typically *λ*_0_ and *σ*) to be estimated without assumptions about the spatial distribution of AC. The detection model is assumed also to predict the sighting events (detected cues, shortened here to ‘cues’) of unmarked animals, and is combined with the number of cues (‘cue count’) to estimate population density. Margenau et al. (2022) treated this as a 2-stage process; Whittington et al. (2025a) showed that a unified 1-stage analysis gave very similar results. Both used Bayesian methods with data augmentation and assumed independence of the telemetry data and total cue counts.

In this paper we develop a fast maximum-likelihood implementation that extends the method and corrects some problems (Fig. 1). We show that the assumption of independence is not justified when cues of telemetered animals are included in the total cue count; the result is over-estimation of the sampling variance and over-coverage of 95% confidence intervals. The solution is to base density estimates on cues of unmarked animals alone. Camera data often include sightings of marked animals that can not be positively assigned to an individual. To ignore these completely would cause bias, and we show how the model may be adapted to include them.

**Figure 1.**
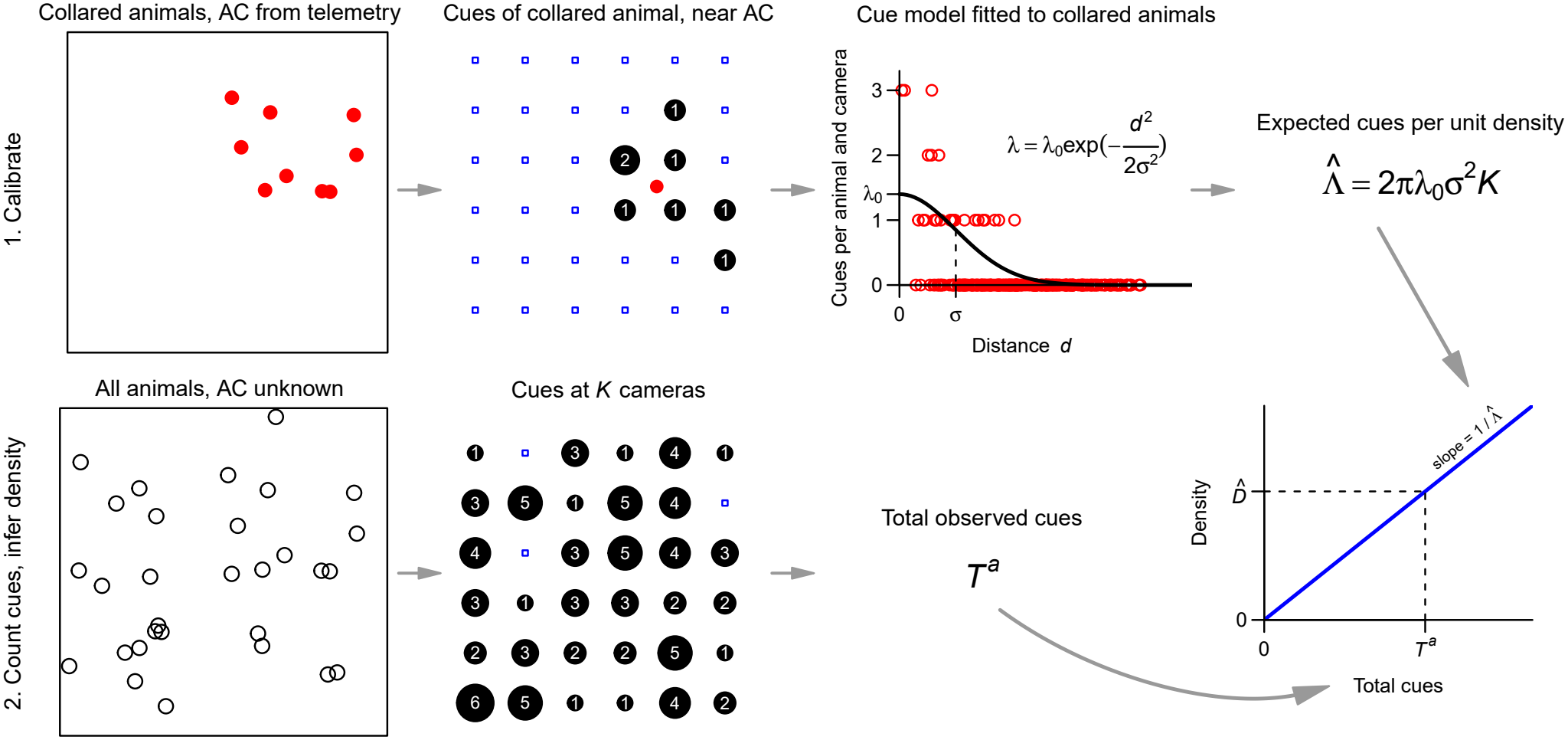
Telemetry-calibrated cue count estimate of population density. The activity centres AC of some individuals are inferred from telemetry; detected and undetected cues of these individuals on array of cameras support a cue-count-vs-distance model. The model is integrated over space to estimate the expected number of cues per unit density 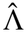 that is divided into the number of all detected cues for an estimate of density. The 2-step process in this schematic applies to a spatially homogeneous population. Our 1-step likelihood-based version includes several extensions, including for spatially varying density.

Maximum-likelihood spatial mark–resight models that treat cues as Poisson-distributed counts suffer from a problem of unmodelled overdispersion due to the clumping of cues from each static individual. Efford & Hunter (2018) estimated a variance inflation factor by simulating at the maximum likelihood estimates and used it as an *ad hoc* correction. We provide an analytic expression for the variance inflation factor that removes the need for simulation.

We evaluate the method by simulation and apply it to data on grizzly bears (*Ursus arctos*) in the Canadian Rockies. Factors that affect the performance of the method are discussed, and we investigate questions of optimal study design. In conventional spatially explicit capture–recapture (SECR) the spacing and extent of the detector array are constrained by the need for recaptures to estimate the spatial scale of detection (Royle et al., 2014; Efford, 2025); the present method does not suffer from this constraint because the spatial scale is largely derived from the telemetry data. Other design questions (detector placement, sample size etc.) can be investigated by simulation. We also provide a fast approximation to the precision of telemetry-calibrated cue count density estimates analogous to that provided by Efford & Boulanger (2019) for SECR.

In the Discussion we note various strengths and weaknesses of the method. We emphasise that the method assumes the same parameter values apply to the calibration sample and the unmarked detections. It will mislead if differing protocols are applied in scoring the marked and unmarked detections, or the calibration sample is unrepresentative with respect to these parameters.

## Methods

This section describes the data, the model for activity centres and cues, the likelihood, the derived estimate of density, and the structural overdispersion of the unmarked counts.

### Data

The data comprise counts of sighting events (‘cues’) at cameras distributed at known locations over a region of interest. Some individuals of the target species are caught and equipped with telemetry devices (collars) that provide an unbiased sample of locations about their otherwise unknown AC. Cues fall into three categories: unmarked, unidentified marked, and both marked and identified to individual. We count sighting events at each camera, whereas Whittington et al. (2025a) recorded presence or absence per camera-occasion.

### Activity centres and cues

The activity centres (AC) **x** of the animals form a Poisson point process with intensity *D*(**x**). Integrals below are over the plane. In practice the integrals are evaluated numerically as sums over a ‘mask’, a fine grid of points covering the area of potential habitat around the cameras (Efford, 2025), with each point representing a cell of known area. The number *N* of AC within the mask is not needed in the Poisson formulation; a fixed-*N* alternative is described under Extensions.

Cameras *k* = 1, …, *K* operate at known locations throughout the survey. An animal with AC at **x** yields cues at camera *k* as a Poisson count with mean *λ*_*k*_ (**x**) = *λ*_0_ *g*{*d*_*k*_ (**x**); *σ*}, where *d*_*k*_ (**x**) is the distance from **x** to camera *k, λ*_0_ is the expected number of cues at a camera, over the whole survey, from an animal centred there, and *σ* is a spatial scale. The function *g* is either half-normal, *g*(*d*; *σ*) = exp{−*d*^2^/(2*σ*^2^)}, or negative exponential, *g*(*d*; *σ*) = exp(−*d*/*σ*). In both cases the integral of *g* over the plane is 2*πσ*^2^. The expected number of cues from all cameras is *L*(**x**) = ∑_*k*_ *λ*_*k*_ (**x**). The survey may be divided into occasions (for example two-week intervals), but the main development concerns only the totals over the survey. Occasions matter when effort or the availability of collared animals varies among them (see Extensions).

Telemetered (collared) animals are indexed *i* = 1, …, *m*. For animal *i* the data are the counts *ω*_*ik*_ of cues identified to the individual at camera *k*, and the *n*_*i*_ ≥ 1 telemetry fixes 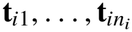. We assume that the fixes of an animal are independent draws from a distribution centred at its AC with density *f* (**t**; **x**, *σ*) = *g*( ∥**t** − **x**∥; *σ*)/(2*πσ*^2^), which has the same shape and scale as the cue detection function. Each cue of a collared animal is identified to the individual with probability *q*; the remaining cues are recorded as ‘unidentified marked’. Cues that are not attributed to a collared animal are ‘unmarked’. Their total number is *T*^*u*^, and the total number of cues of unidentified marked animals is *T*^*m*^. Both totals are used without regard to the camera at which each cue was recorded. The detection parameters are *θ* = (*λ*_0_, *σ, q*); the intensity *D*(**x**) depends on density parameters *ϕ*, which for a homogeneous population is the single parameter *D*.

### Likelihood

The likelihood is a product of factors for the three categories of cue: identified cues and fixes of the collared animals, unidentified marked cues, and unmarked cues, which contribute two factors, their total and their pattern across cameras. The cues of a collared animal enter once, in the first and second factors, and are not part of *T*^*u*^. This distinguishes the method from one in which all cues are pooled and the identified cues are then modelled again.

#### Collared animals

Collars may be deployed in a way that depends on location, but the collared animals are assumed to be representative of the population in their detectability. Given the AC **x** of collared animal *i*, its identified counts are independent Poisson and its fixes are independent draws from *f*, so

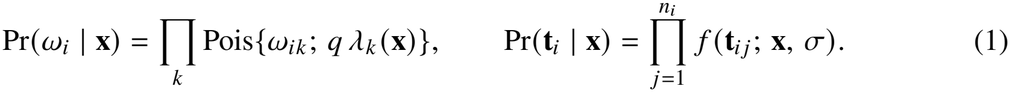

The contribution of animal *i* integrates over its unknown AC, taken to be equally likely anywhere (the constant density is omitted because it does not depend on *θ*):

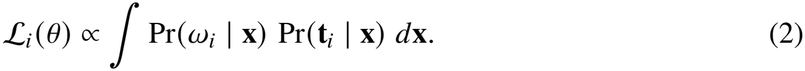

The integral is over the plane. The fixes confine the integrand to within a distance of the order of 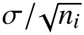of the animal’s mean fix, so the integral converges and the assumption has little influence unless fixes are few. Collared animals that were never sighted (all *ω*_*ik*_ = 0) are retained, because their absence from the cameras is informative about *λ*_0_.

The integrand Pr(*ω*_*i*_ | **x**) Pr(**t**_*i*_ | **x**) also defines a posterior distribution for the AC of animal *i*. We carry forward two of its properties, the posterior mean and variance of *L*(**x**), the animal’s expected cue count over all cameras,

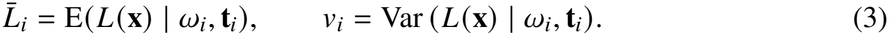

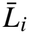 is the number of cues we expect collared animal *i* to have produced during the survey. These cues are removed from the population total in the next step.

#### Unmarked cues

The population as a whole produces *J*_1_ = *∫ D*(**x**) *L*(**x**) *d***x** cues in expectation. The unmarked cues are those that remain when the cues of the collared animals have been removed, so their expected number is

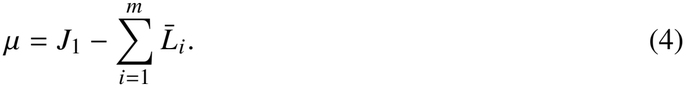

The removal needs no model of how collars were deployed; the collared animals’ cues are estimated from their own data. The total *T*^*u*^ is not exactly Poisson, because its variance exceeds its mean. We nevertheless base the likelihood for *µ* on the Poisson probability Pois(*T*^*u*^; *µ*), because the resulting estimates are consistent whenever the mean is correct. The variance is corrected separately (see Structural overdispersion). For a homogeneous population,

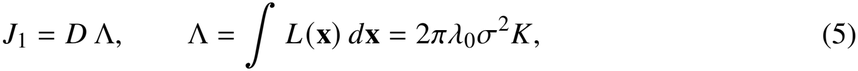

where Λ is the expected number of cues at *K* cameras per unit density. The expression for Λ follows from the integral of *g* and holds for both the half-normal and the negative exponential. It requires that the mask extends beyond the cameras by enough to include nearly all the cues of an animal near its edge: about 3*σ* (half-normal) or 7*σ* (negative exponential) for 99% of cues. With a smaller mask, Λ is the sum over the mask points of the expected cues per animal, which is less than 2*πλ*_0_*σ*^2^*K* because animals centred outside the mask (whether beyond its edge or in excluded non-habitat) are not counted.

The total *T*^*u*^ is used for the level of density (its overall magnitude, apart from any variation in space) instead of the counts at each camera because the cues of one animal are positively correlated across cameras. A product of independent Poisson terms for the counts at each camera would overstate the information about the level, whereas the dependence of the total can be accounted for exactly (see Structural overdispersion). The counts at individual cameras are nevertheless informative in a different way. Given their total, the counts are multinomial, with cell probabilities proportional to the expected cue rates of the whole population at each camera (Appendix S3). These probabilities describe the pattern of the unmarked cues across cameras. They do not depend on the level of density, but they do depend on *θ* (through camera covariates on *λ*_0_ or *σ* and the truncation of detection by the edge of the mask) and on any spatial variation in *D*. We write the corresponding multinomial likelihood as ℒ_*p*_ (*θ, ϕ*). When density is uniform, nothing differs among cameras except usage, and the mask is large enough, the factor is constant and contains no information about *θ*.

#### Unidentified marked cues

A cue of a collared animal is unidentified with probability 1 − *q*, so *T*^*m*^ has a Poisson distribution with mean 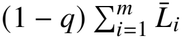. Ignoring these cues, or adding them to the unmarked cues, overstates density. When no unidentified marked cues are recorded, all cues of collared animals are taken as identified (*q* = 1).

#### Combined likelihood

The combined likelihood is

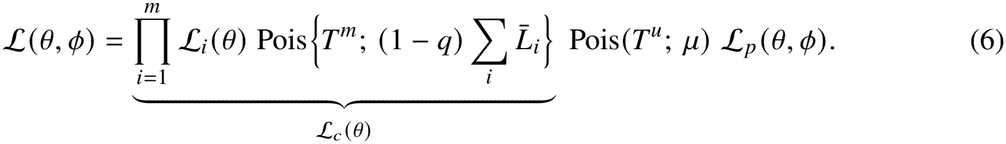

The first two factors, which we write as ℒ_*c*_ (*θ*), depend only on the detection parameters. The factor Pois(*T*^*u*^; *µ*) carries the level of density, through *J*_1_ in Eq. 4. The factor ℒ_*p*_ carries the pattern of unmarked cues across cameras; it contributes to the estimates of *θ* and of the coefficients of any spatial density model, but not to the level of density. For comparison, the product likelihood implied by the 1-stage model of Whittington et al. (2025a) is 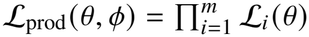 Pois(*T*^*a*^; *J*_1_), where *T*^*a*^ = *T*^*u*^ + *T*^*m*^ + ∑_*i,k*_ *ω*_*ik*_ is the number of cues from all animals.

Estimates of (*θ, ϕ*) are the values that maximise ℒ (*θ, ϕ*), found numerically. The variance matrix of the estimates is estimated by the inverse of the observed information, the matrix of negative second derivatives of log ℒ at the maximum, and confidence intervals are based on the asymptotic normality of the estimates on the log scale.

The variance is adjusted for overdispersion by scaling the log-likelihood of each of the unmarked factors, Pois(*T*^*u*^; *µ*) and ℒ_*p*_, by its own variance inflation factor, *ĉ* and *ĉ*_*p*_ respectively (see Structural overdispersion below); no adjustment is needed for *T*^*m*^. Strictly the product is a composite likelihood, because the posterior means 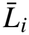 stand in for the unknown cues of the collared animals at their unknown AC, and because the two factors for the unmarked cues use different means.

### Structural overdispersion

The variance of the unmarked total exceeds its Poisson variance (its mean) because the cues of one animal are clumped at nearby cameras. Following Efford & Hunter (2018) we allow for this in the manner of a quasi-likelihood: the logarithm of each Poisson factor is divided by a variance inflation factor *ĉ* ≥ 1, which inflates variances and confidence intervals but hardly changes point estimates. Efford & Hunter obtained *ĉ* by simulation; here it is calculated directly. The unmarked total is a compound Poisson sum (a Poisson number of animals, each giving a Poisson number of cues), and once the collared animals’ cues are removed

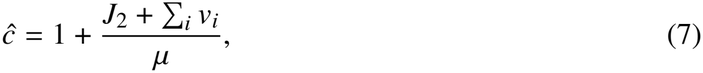

where *J*_2_ = ∫ *D*(**x**) *L*(**x**)^2^ *d***x** is the extra variance from clumping of an animal’s cues and *v*_*i*_ is the posterior variance of the cues removed for collared animal *i* (Appendix S1). *ĉ* is calculated at the fitted parameters in a second pass and held constant while the likelihood is maximised. It allows for clumping of cues within animals, but not for clumping beyond that. The pattern factor ℒ_*p*_ has its own factor, *ĉ*_*p*_, the Pearson dispersion of the camera counts about their fitted pattern (Appendix S3).

### Derived estimate of density

The collared animals’ data alone, through the likelihood ℒ_*c*_ (*θ*), estimate the detection parameters *θ*. For a homogeneous population (*ϕ* = *D*) and *q* = 1 (so that *T*^*m*^ is absent) this allows us to compute a derived estimate of density as in Fig. 1,

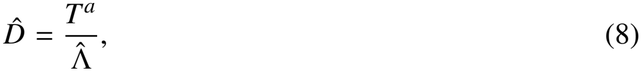

where *T*^*a*^ = *T*^*u*^ + ∑_*i,k*_ *ω*_*ik*_ is the number of cues recorded and 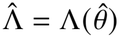 is the expected number of cues per unit density, computed from 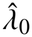 and 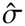 (Eq. 5). This is the same as the estimate from maximising ℒ_*c*_ (*θ*) Pois(*T*^*u*^; *µ*). The pattern factor ℒ_*p*_ also depends on *θ*, so including it changes 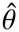 slightly, but Eq. 8 still holds, because the baseline *λ*_0_ cancels from the cell probabilities and the likelihood equation for *λ*_0_ is unchanged: the expected and recorded cues of the collared animals are equal, 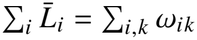. The collared animals calibrate the cue rate of an average animal, and the size of the collared sample carries no information about density.

## Extensions

### Fixed *N*

The main text takes the number of animals to be Poisson. In the alternative ‘fixed-*N*’ case the AC are *N* points distributed independently with density *D*(**x**)/*N* over a region *R*, where ∫_*R*_ *D*(**x**) *d***x** = *N* and integrals are over *R* (in practice the area covered by the mask). Expected cue counts are the same for both forms, but the variance of the total number of cues from the whole population, *T*, is smaller: 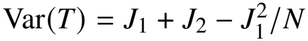 (Appendix S1), and the variance inflation factor in Eq. 7 uses 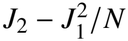 in place of *J*_2_. The correction falls as *R* is enlarged, so the fixed-*N* value of *ĉ* approaches the Poisson-*N* value. Because the variance depends on the choice of *R*, confidence intervals are conditional on an arbitrary region; the Poisson-*N* form has no such dependence (Efford & Fletcher, 2025), and it is generally the appropriate form for analysing field data. We use fixed *N* only in the simulations that match the design of Whittington et al. (2025a).

### Unequal effort

If camera *k* operated for a fraction *U*_*ks*_ ∈ [0, 1] of occasion *s* (*s* = 1, …, *S*), the cue rate becomes *λ*_*ks*_ (**x**) = *U*_*ks*_ *λ*_0_ *g*{*d*_*k*_ (**x**)}, with *λ*_0_ now the expected number of cues per unit effort. The counts are *ω*_*iks*_, *L*(**x**) = ∑_*k,s*_ *λ*_*ks*_ (**x**), and Λ = 2*πλ*_0_*σ*^2^ ∑_*k,s*_ *U*_*ks*_: the number of cameras *K* in Eq. 5 is replaced by the total effort. Nothing else changes.

### Incomplete availability for sighting

The collar of an animal may fail, or be deployed, partway through the survey, so that the animal can be recognised as marked for only part of the time. Let *u*_*is*_ ∈ [0, 1] be the fraction of occasion *s* for which animal *i* could be recognised as marked (*u*_*is*_ = 1 in the main text). The cue rate of animal *i* while marked is

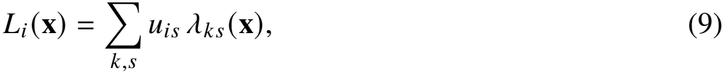

which replaces *L*(**x**) in Eq. 3, and the mean of the identified count *ω*_*iks*_ in Eq. 2 becomes *q u*_*is*_ *λ*_*ks*_ (**x**). Cues of a collared animal while it is not recognisable remain in *T*^*u*^ and are not removed. If availability is ignored, periods without a working collar are treated as occasions on which the animal was not detected, detection is underestimated and density overestimated.

### Marked animals without fixes

The likelihood could in principle include animals that are marked by some other means and have no telemetry fixes. We do not recommend this. Without fixes the integral for ℒ_*i*_ is not confined, so it must be taken over a bounded region and its value depends on the extent of that region and on the assumed distribution of the AC; the spatial scale is no longer determined by telemetry; and the assumption that marked animals are representative in their detectability is harder to defend if marking favoured animals that are easy to detect. We have not tested this case.

### Binary detections

Sometimes only the presence of a detection is recorded for each camera on each occasion, or the counts are so clustered (for example repeated photographs of an animal at one camera) that a Poisson distribution for repeated cues is doubtful. The unmarked data can then be reduced to the number of camera-occasions with a detection, and the detection of an animal is described by a probability and not a rate. We develop the required theory and test it by simulation in Appendix S2. With Poisson cues nothing was gained by this: the precision of the binary and count estimates was similar. When the variance of the cue count was three to five times its mean, the confidence intervals from the count model covered the target density in only 76–88% of simulations, whereas those from the binary model remained near nominal (93–95%) (Appendix S2: Table S4). The binary model has two disadvantages: it uses less information when cues are not clustered, and its estimates are biased low where animals are concentrated in patches and the cameras saturate locally (Appendix S2: Table S1).

### Classes

If collared animals fall into known classes (for example sex), then *λ*_0_, *σ* and *q* may differ among classes, and each collared animal uses the parameters of its own class. The unmarked cues come from the whole population, so their expected number depends on the proportions *π*_*r*_ of the classes in that population: *J*_1_ = ∑_*r*_ *π*_*r*_ ∫ *D*(**x**) *L*_*r*_ (**x**) *d***x**, and similarly *J*_2_. These proportions may or may not be reflected in the collared sample. If collaring favoured one class, the collared sample gives the wrong *π*_*r*_, and density is biased unless *π*_*r*_ is given an external value (Appendix S3). In SECR, a source of bias such as sex differences in detection is usually removed by putting it in the model. Here it is not removed but made visible: it becomes an explicit assumption about *π*_*r*_, whose effect can be explored by varying it.

### Density covariates

Under a model such as log *D*(**x**) = *β*_0_ + *β*_1_*z*(**x**), the pooled total determines the level *β*_0_. The pattern factor ℒ_*p*_ determines the other coefficients. It uses the population cue rates and requires a variance that allows for the dependence among cameras. Appendix S3 gives the likelihood and the variance.

### Density over time

When surveys are repeated over several periods (sessions), the likelihood is a product over sessions provided they are independent, for example if different animals are collared each period. Density can then differ among sessions, or follow a trend or other session covariate, in the same way as it follows spatial covariates, and the detection parameters can differ among sessions. Sessions with no telemetry are allowed if detection parameters are assumed constant or follow another identifiable between-session model. Margenau et al. (2022) instead modelled density with a trend and first-order autoregressive errors, and the detection parameters with a first-order autoregressive process on the log scale, to allow for temporal autocorrelation. That requires a further, hierarchical, layer of modelling that we have not implemented.

### Implementation

The methods were implemented in version 5.6.2 of the R (R Core Team, 2026) package ‘secr’ (Efford, 2026a). Calculations were checked against an independent implementation using automatic differentiation and the Laplace approximation in the R package ‘RTMB’ (Kristensen et al., 2016; Kristensen, 2026). It was efficient to use Gauss–Hermite quadrature to integrate the likelihood of AC locations from telemetry, rather than summation over pixels (see ?details in Efford, 2026a). The binary model described under Extensions is experimental. It was programmed in RTMB (Appendix S2) and is not available in ‘secr’.

### Comparing models

Models fitted to the same data can be compared by AIC computed from the quasi-likelihood (QAIC; Lebreton et al. 1992), but only if every model is scaled by the same *ĉ* and *ĉ*_*p*_. The clumping of cues that *ĉ* describes is a property of the data, but *ĉ* and *ĉ*_*p*_ are calculated from the fitted parameters and so differ slightly between models. A difference of 1% can change the log-likelihood by tens of units because the scaled terms are large, and differences in AIC would then be uninformative. The log-likelihood of each model must therefore be recomputed with the values of *ĉ* and *ĉ*_*p*_ of the most general model in the set.

## Case study: grizzly bears in the Canadian Rockies

Whittington et al. (2025a,b) surveyed grizzly bears with automatic cameras across parts of the central Canadian Rockies over several years. We analysed their data for 2012–2016, the years with published data in which collared bears were photographed. Cameras spanned Banff, Kootenay and Yoho National Parks, and the adjoining Ya Ha Tinda region; we refer to this as the Banff study. Between 200 and 317 cameras operated each year from May to September (11 two-week intervals), and each photographic event of a bear was counted as a cue. Between 6 and 13 bears per year carried GPS collars (Table 3). One GPS location was selected at random on each day for each bear. A bear was treated as marked only on occasions when its collar was working. Appendix S5 gives further methods and results for this case study; the R code is archived with the other data and code (Open research statement).

We fitted telemetry-calibrated cue count models with the function ‘secr.fit’ in version 5.6.2 of the R package ‘secr’ (Efford, 2026a). The potential habitat (‘mask’) was the same region discretized as 4-km pixels by Whittington et al. (2025a) and covered 35,120 km^2^. We fitted models with both negative exponential (‘HEX’) and half-normal (‘HHN’) detection functions. In each, *λ*_0_ and *σ* either differed between the sexes or did not, and *λ*_0_ either depended on the presence of a rub tree at the camera or did not, giving four detection models (null, sex, rub tree, and sex and rub tree). Detection parameters were assumed constant across years, and the number of animals was Poisson. The variance inflation factor for the unmarked cues was *ĉ* = 7.4.

The collared sample was 68% female. We fixed the sex ratio of the population at 59% female, the value used by Whittington et al. (2025a) on the basis of previous DNA-based studies (Boulanger et al., 2018).

We report the HEX model with sex and rub tree effects, which had the best support. Estimated annual density was 12.1–13.7 bears per 1000 km^2^, with 95% confidence intervals spanning roughly 10–17 (Table 3). A model with the same density in every year was favoured over year-specific densities (ΔAIC 6.9) and over a log-linear trend (ΔAIC 1.9); it gave 12.9 bears per 1000 km^2^ (95% CI 10.9–15.2). Detection at cameras with a rub tree was 1.9 times that at other cameras (log-scale coefficient 0.64, SE 0.07). Males had lower *λ*_0_ and larger *σ* than females (Table 4), but the difference was not fully compensatory (Efford & Mowat, 2014): *a*_0_ = 2*πλ*_0_*σ*^2^ was 2.1 times greater in males (95% CI 1.6–2.8), so a male produced about twice as many cues as a female. With a common *ĉ* and constant density, the model with sex and rub tree effects on detection was preferred (ΔAIC = 74 for sex alone, ΔAIC = 878 for rub tree alone and ΔAIC = 953 for neither; Table 4).

The derived estimate (Eq. 8) shows how these densities arise. In 2015, 254 cameras recorded 835 unmarked and 75 identified cues, so *T*^*a*^ = 910. At a density of one bear per 1000 km^2^, the fitted detection parameters gave an expected 46.3 cues if all bears were female and 96.4 if all were male, so 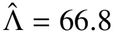 for a population that is 59% female. Then 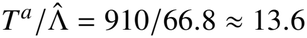 bears per 1000 km^2^, close to the fitted 13.7 (Table 3). The collared bears determine the denominator, and the cue count supplies the numerator.

Density estimates changed little among the eight combinations of detection function (‘HEX’ or ‘HHN’) and detection model (null, sex, rub tree, sex and rub tree), with estimates of the constant density ranging from 12.5 to 14.5 bears per 1000 km^2^ (Appendix S5: Table S1). They also depended on the assumed sex ratio: in the HEX model with sex and rub tree effects and a single density for all years, the estimate rose from 12.1 to 13.6 bears per 1000 km^2^ as the percentage of females rose from 50% to 66%, because females produce fewer cues per animal (Fig. 2). Estimating the percentage from the collared bears (68% female) gave 13.9 bears per 1000 km^2^ (95% CI 11.4–16.8).

**Figure 2.**
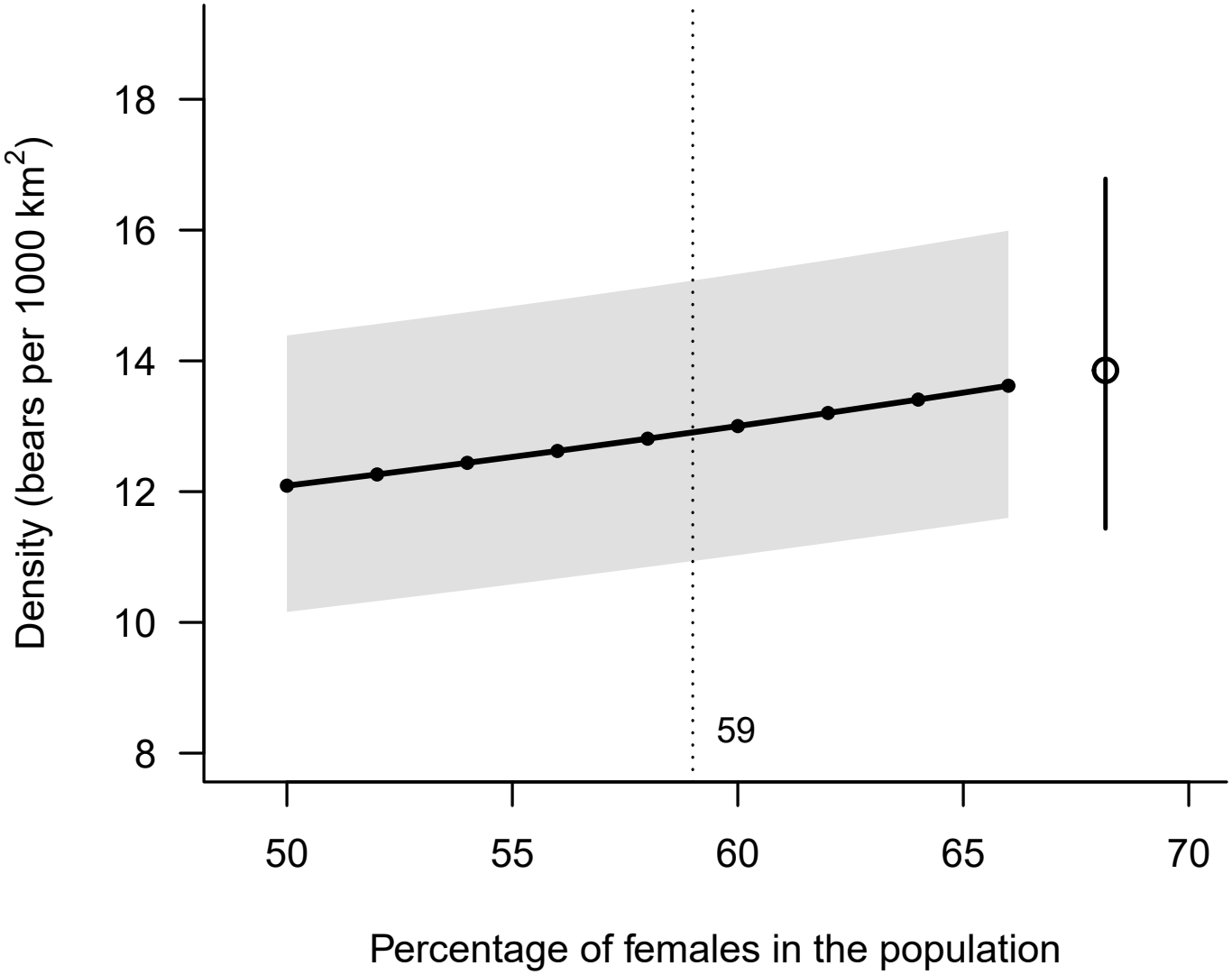
Sensitivity of Banff grizzly bear density (constant over 2012–2016) to the assumed percentage of females in the population. The line and points are estimates with the percentage fixed; the shaded band is the 95% confidence interval. The dotted line marks 59%, the value used. The open circle and bar show the estimate and 95% confidence interval when the percentage was estimated from the collared bears (68% female).

## Simulations

### Corrected vs product likelihood

We first compared the corrected likelihood with the product likelihood implied by the 1-stage model of Whittington et al. (2025a), using their design. The 81 cameras were in a square 90 units on a side, sampled for 5 occasions, with *σ* = 8 units and *λ*_0_ = 0.54 (their higher detection rate). A fixed number of AC (*N* = 120) were distributed uniformly at random over a square region extending 30 units beyond the cameras. The number of cues per animal at each camera was Poisson with a half-normal function of distance, with the same *σ* as the telemetry fixes. The calibration sample comprised 5, 10, 20 or 40 animals drawn with weighting proportional to the single-occasion probability of detection at the cameras (‘centred’ deployment, mimicking the grid-weighted selection of Whittington et al.). Each collared animal had 100 telemetry fixes. Both likelihoods were fitted to each of 1000 replicate datasets per scenario, using the fixed-*N* form of the variance (see Extensions) to match this design; the other simulations use Poisson *N*. We also simulated data for SECR from the same scenario, but with no telemetry and all individuals identified.

We excluded a few replicates that produced unrealistic density estimate far above true density. We set the limit at 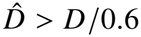, mirroring the data augmentation limit of Whittington et al. (*N*/0.6) and excluding 9 of 1000 replicates at 5 collars, none otherwise.

The point estimates from the two likelihoods were identical (Table 1), with relative bias between 0.001 and 0.025. The model-based RSE from the corrected likelihood agreed closely with the empirical CV of the estimates (for example 0.094 against 0.094 with 40 collars). The product likelihood overstated the RSE and the overstatement increased with the number of collars (RSE ratio 1.06 with 5 collars, 1.22 with 40). Coverage of 95% confidence intervals was 0.97–0.98 with the product likelihood and 0.95–0.97 with the corrected likelihood, which is closer to nominal but not exactly on it. The over-coverage of the product likelihood is of the size reported by Whittington et al. (mean 96.7%).

**Table 1:**
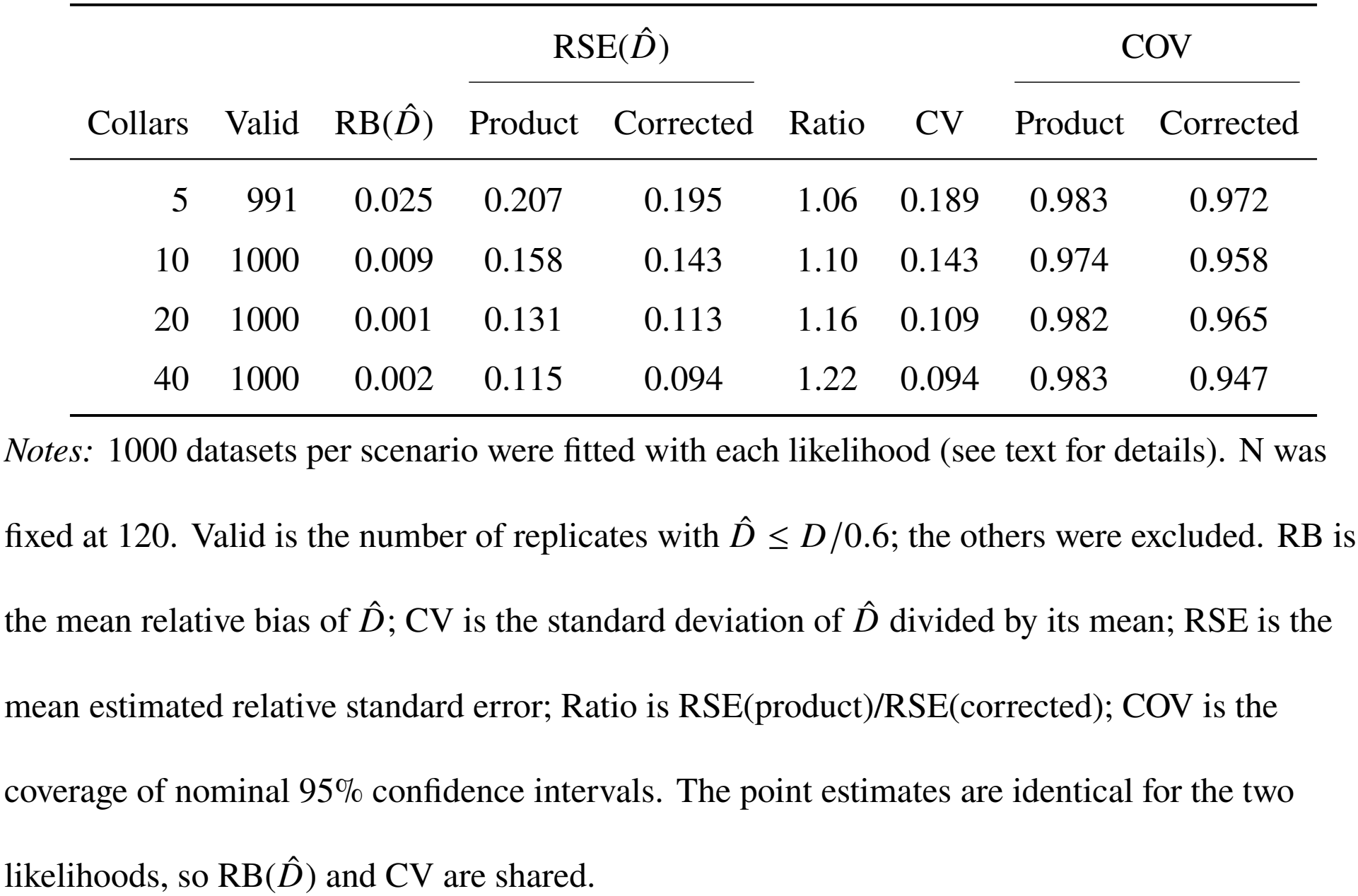
Comparison of simulated density estimates assuming independence between detection histories and cue counts (‘Product’) or not (‘Corrected’). Variance is overstated under the independence assumption.

SECR with complete identification and no telemetry gave unbiased estimates 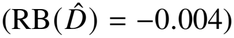 with high precision (RSE = 0.069, compared to RSE = 0.094 for 40 collars with telemetry) and nominal coverage of 95% confidence intervals (Efford et al., 2026).

### Validation vs Whittington et al. (2025a)

Simulations in ‘secr’ matching the 24 scenarios of Whittington et al. (2025a), but using the corrected likelihood, are archived in Efford (2026b). Confidence interval coverage was improved, as predicted here, and bias was somewhat reduced. Execution time is hard to compare precisely because it depends on the processor(s) and factors specific to ‘secr’ such as the extent and discretization of the habitat, but differed by a factor of at least 50 (4.5 seconds per replicate in ‘secr’ with 18 cores compared to 297 seconds per replicate in the original) (Efford, 2026b).

### Selective deployment and patchy habitat

We then performed further simulations to evaluate the effect of spatial bias in the calibration sample under conditions of uniform and heterogeneous density. The simulated detector array comprised 81 cameras in a square 90 units on a side sampled for 5 occasions, as in Whittington et al. (2025a). Here, we placed AC in a larger region extending 60 units beyond the detectors. Our scenario matched their scenario for higher density (53.33 / 10000 sq. units) and higher detection rate (*σ* = 8 units, *λ*_0_ = 0.54). The number of AC was allowed to vary with Poisson expectation 235.2 (Poisson *N*). The distribution of AC was either uniform throughout or concentrated in randomly defined habitat patches that covered 50% of the region. The calibration sample (*n* = 20) was drawn either uniformly at random from the simulated AC (and hence proportional to density in the random-habitat scenario) or with weighting proportional to the single-occasion probability of detection at the cameras, mimicking the grid-weighted selection in Whittington et al. (2025a). Fig. 3 illustrates the scenarios. We simulated 100 circular bivariate normal fixes for each telemetered animal. The number of detections per animal and occasion at each camera was modelled as half-normal with the same *σ* as the telemetry fixes.

**Figure 3.**
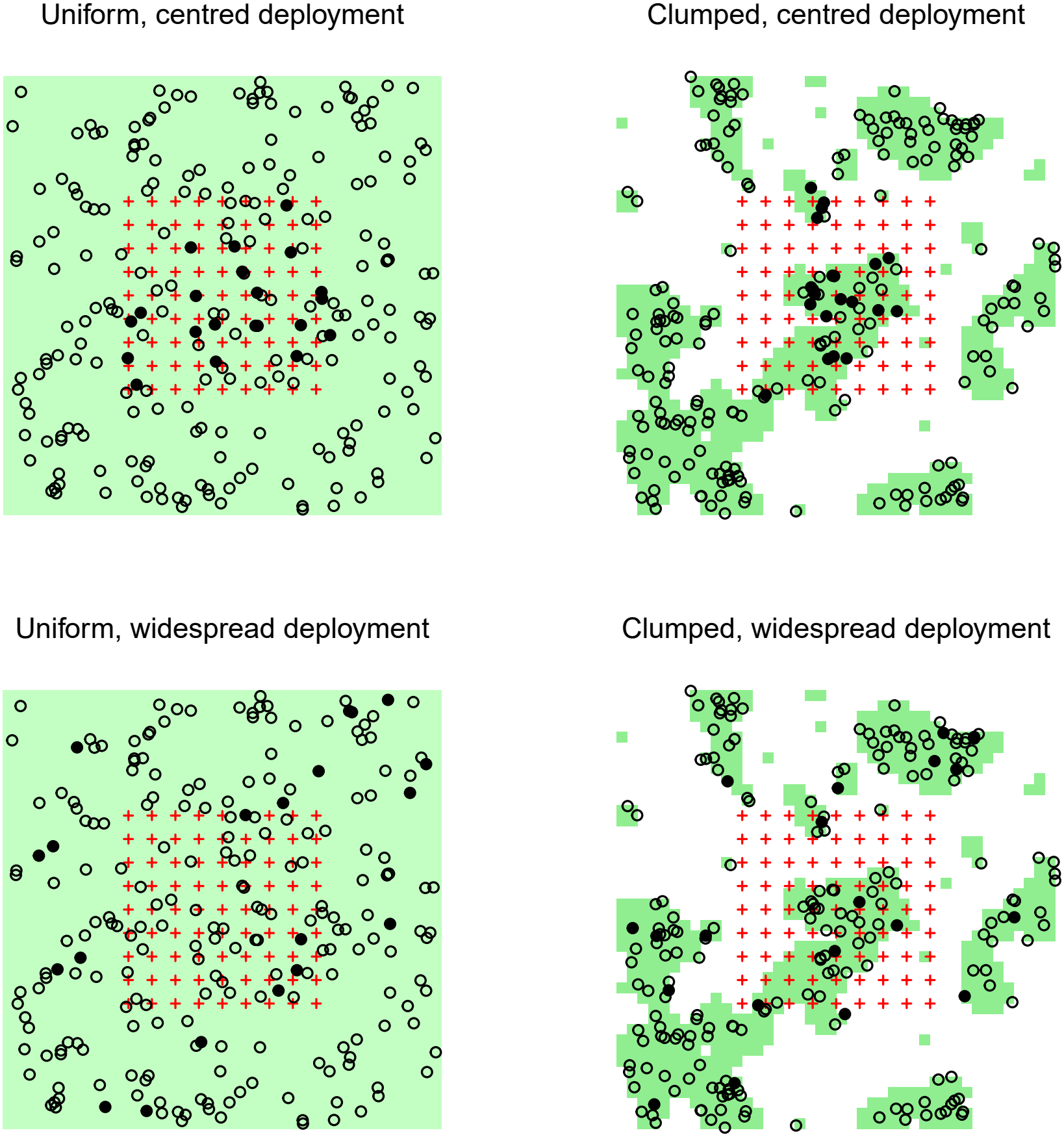
Simulation scenarios for the distribution of activity centres (AC). AC of the telemetry sample are shown as filled circles. Detector sites are shown as red crosses.

A uniform-density model was fitted to 1000 replicate datasets from each scenario. The potential habitat was represented by the full region discretized as 5-unit-square pixels. We evaluated model performance in terms of relative bias RB(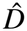), precision RSE(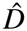), and the coverage of 95% confidence intervals. With patchy habitat the cameras sample only the density near them, so coverage was assessed against two targets: the global density *D* (the unweighted mean of the true density surface over the region), and the replicate-specific local density *D*_cw_, the mean of the true surface weighted by the expected cues of an animal centred at each point (Appendix S3: Eq. S6), which depends on the cameras and on the simulated surface (Efford & Fletcher, 2025). The two are equal for uniform AC. Simulation code and detailed results are in Efford et al. (2026).

Bias in 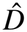 was small and mostly positive (Table 2): for uniform AC it was 1.1% with centred collars and 3.4% with widespread collars. Bias fell as the number of collars increased (Appendix S4: Table S1). This pattern may be explained by the form of Eq. 8 in which 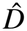 is a ratio with 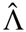 in the denominator. Because 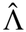 is estimated from the collared animals alone, and is independent of the unmarked cues that form most of the numerator, 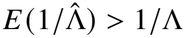 (Jensen’s inequality) leads to upward bias in 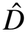 of approximately 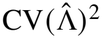, even if 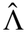 is unbiased. The effect is small when many collared animals are detected, and larger with few collars or low detection, when *λ*_0_ and *σ* are estimated less precisely (Appendix S4: Table S1). For centred collars the observed bias was of the same order as 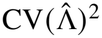 (for example 1.7% against 2.7% with 5 collars). With few widespread collars the estimates were unstable and that approximation does not apply.

**Table 2:** Density estimates from the corrected likelihood under contrasting scenarios for the deployment of collars (arbitrary central vs uniform widespread) and distribution of activity centres.

| Habitat | Deployment | Valid | RB(*D̂*) (SE) | RSE(*D̂*) | COV | Adjusted |
|---|---|---|---|---|---|---|
| uniform | centred | 1000 | 0.011 (0.005) | 0.146 | 0.933 | 0.933 |
| clumped | centred | 1000 | −0.011 (0.009) | 0.151 | 0.662 | 0.955 |
| uniform | widespread | 1000 | 0.034 (0.007) | 0.211 | 0.949 | 0.949 |
| clumped | widespread | 996 | 0.019 (0.011) | 0.224 | 0.799 | 0.953 |

*Notes:* 1000 replicates per scenario (see text for details). N was Poisson. Habitat is the distribution of activity centres (AC): uniform, or concentrated in random patches covering 50% of the region (clumped). Deployment is the selection of collared animals: centred (probability proportional to the probability of detection at the cameras) or widespread (uniform random sample of AC). Valid is the number of replicates with a successful fit. RB is the mean relative bias of *D̂* relative to the true global density *D*; RSE is the mean estimated relative standard error; COV is the coverage of 95% confidence intervals for *D*; Adjusted is the coverage of the replicate-specific local density *D*<sub>cw</sub> (defined in the text; equal to *D* for uniform AC).

**Table 3:**
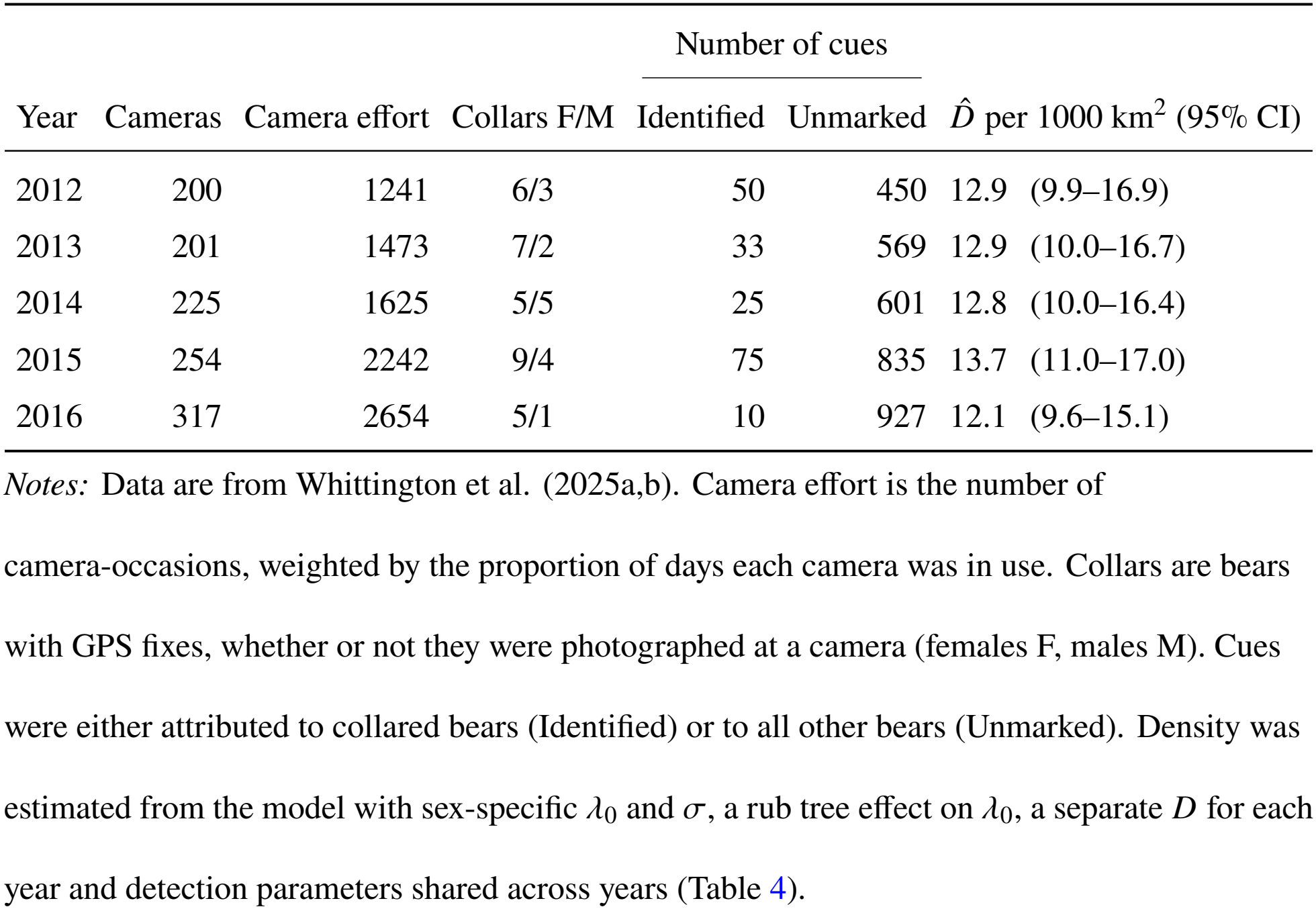
Estimated density of grizzly bears in the Banff study 2012–2016. Density changed little among years, despite large differences in camera effort and in the number of collared bears.

|  |  |  |  | Number of cues |  |  |  |
| Year | Cameras | Camera effort | Collars F/M | Identified | Unmarked | *D̂* per 1000 km<sup>2</sup> (95% CI) |  |
|---|---|---|---|---|---|---|---|
| 2012 | 200 | 1241 | 6/3 | 50 | 450 | 12.9 | (9.9–16.9) |
| 2013 | 201 | 1473 | 7/2 | 33 | 569 | 12.9 | (10.0–16.7) |
| 2014 | 225 | 1625 | 5/5 | 25 | 601 | 12.8 | (10.0–16.4) |
| 2015 | 254 | 2242 | 9/4 | 75 | 835 | 13.7 | (11.0–17.0) |
| 2016 | 317 | 2654 | 5/1 | 10 | 927 | 12.1 | (9.6–15.1) |

*Notes:* Data are from Whittington et al. (2025a,b). Camera effort is the number of camera-occasions, weighted by the proportion of days each camera was in use. Collars are bears with GPS fixes, whether or not they were photographed at a camera (females F, males M). Cues were either attributed to collared bears (Identified) or to all other bears (Unmarked). Density was estimated from the model with sex-specific *λ*<sub>0</sub> and *σ*, a rub tree effect on *λ*<sub>0</sub>, a separate *D* for each year and detection parameters shared across years (Table 4).

**Table 4:** Telemetry-calibrated cue detection model for Banff grizzly bears 2012–2016.

|  | *λ*<sub>0</sub> |  |  |
| Sex | No rub tree | Rub tree | *σ* (km) |
|---|---|---|---|
| Female | 0.211 (0.173–0.258) | 0.400 (0.323–0.495) | 3.56 (3.49–3.64) |
| Male | 0.137 (0.109–0.173) | 0.260 (0.205–0.330) | 6.37 (6.16–6.59) |

*Notes:* Estimates are from the negative exponential model with parameters shared across years; 95% CI in parentheses. *λ*<sub>0</sub> is the expected number of cues per camera-occasion for an animal centred at the camera, with and without a rub tree at the camera; *σ* is the scale of the negative exponential hazard. The population was assumed to be 59% female. Models with detection parameters differing by sex and by rub tree were compared by AIC, for models with the same density in every year and with *ĉ* set to its value for the Sex + rub tree model: Sex + rub tree ΔAIC = 0; Sex ΔAIC = 74; Rub tree ΔAIC = 878; Null ΔAIC = 953.

Coverage of confidence intervals for 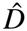 was close to the nominal level for the uniform-AC scenarios. For the clumped-AC scenarios, coverage of the global density was below-nominal; this is expected because the cameras sample only the local density and random variation in local density relative to the expected (global) density is not included in the variance from a single survey (Efford & Fletcher, 2025). Coverage of the replicate-specific local density *D*_cw_ was close to nominal (Table 2).

Selection of the calibration sample from AC near the detectors reduced the proportion of all-zero detection histories in the calibration sample from 67% to 4% and improved the precision of 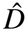 from about 0.21 to 0.15. There was no evidence that spatial bias in the calibration sample caused bias in density estimates.

## Study design

The optimal design of field studies using camera traps is of great practical concern (Salvatori et al., 2026; Sereno-Cadierno et al., 2026). Optimisation of the study design for telemetry-calibrated cue counts does not face the same questions as SECR. Telemetry locations will usually be much more numerous than detected cues, and hence will dominate the estimate of spatial scale *σ*. The spacing and extent of the camera array are therefore not constrained by the need to estimate *σ* (cf Efford, 2025 Ch. 8).

Precision still depends on the amount of data, in two ways. The cues of unmarked animals determine how well the density is estimated once the cue rate is known; they increase with the number of cameras, the duration of operation and the detection rate. The cues of the collared animals determine how well the cue rate is known; they increase with the number of collars detected and with the effort. Adding collars beyond the point where the second source is large relative to the first brings little gain, because the precision then reaches a floor set by the unmarked cues (see Predicting precision).

### Number of collars

We repeated the simulations of Table 2 with 5, 10, 20 and 40 collars (Appendix S4: Table S1). What matters is the number of collared animals that are actually detected. With collars drawn preferentially from animals near the cameras (centred deployment), nearly all were detected; precision improved with their number (the relative standard error fell from 0.21 with 5 collars to 0.13 with 40), bias did not exceed 2%, and coverage of the local density *D*_cw_ was 94–96% throughout. With collars drawn at random from all animals (widespread deployment) only about a third were detected (1.7 of 5 collars, 13 of 40), precision was poorer (relative standard error 0.43 with 5 collars, 0.17 with 40) and small samples were unstable: with 5 collars 9–13% of estimates exceeded *D*/0.6, the bias was 11–13%, and coverage was about 90%; with 10 collars the bias was 5–9%. In these simulations the bias was below about 2% whenever ten or more collared animals were detected, and the number of collars to deploy therefore depends on how many are likely to be detected, and so on the deployment. The results are for one design (81 cameras, *σ* = 8, *D* = 53.3, 100 fixes per collar) and assume identical behaviour among individuals; the number of fixes was not varied.

### Predicting precision

The number of collars needed for a target precision can be predicted without simulation. For a homogeneous population with *q* = 1, 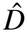 is a ratio, 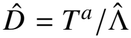, so its squared relative standard error is approximately the sum of the squared relative errors of the numerator and the denominator. These are estimated from different data (the unmarked cues, and the cues and fixes of the collared animals), so we treat them as independent:

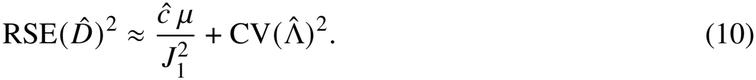

Here *J*_1_ is the expected total of cues from the population, *C* the expected number of cues from the collared animals, and *µ* = *J*_1_ − *C* the expected number of unmarked cues. The first term is the variance of the unmarked total relative to *J*_1_, with *ĉ* from Eq. 7. It hardly changes with the number of collars, because removing collared animals lowers *µ* and raises *ĉ* in proportion. The collars act through the second term, the precision of the cue rate per animal. This is approximately 1/*C*, but is computed as the mean of 1/(number of collar cues) over where the collars happen to fall (Appendix S4). The averaging matters when collars are few or widespread, because the information is then dominated by the chance that no collar is near the detectors.

### Agreement with simulation

Predictions agreed closely with the simulated precision (points in Fig. 4). Over 20 simulated settings in which *D, λ*_0_, *σ*, the number of occasions and the number of collars were varied, the ratio of predicted RSE to the empirical RSE (the SD of 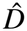 over replicates divided by its mean) was between 0.92 and 1.23 (Appendix S4: Fig. S1). The ratio was 0.93–1.09 for widespread collars; for centred collars the prediction was up to 23% too high in some settings, for a reason we do not know, and so errs on the side of caution. As collars are added the predicted RSE flattens at a floor set by the unmarked count, which no number of collars can lower. The prediction is for uniform AC and does not include extra variance from clumped AC or other departures from the model; these limits, the simulations, and software for the calculation are described in Appendix S4.

**Figure 4.**
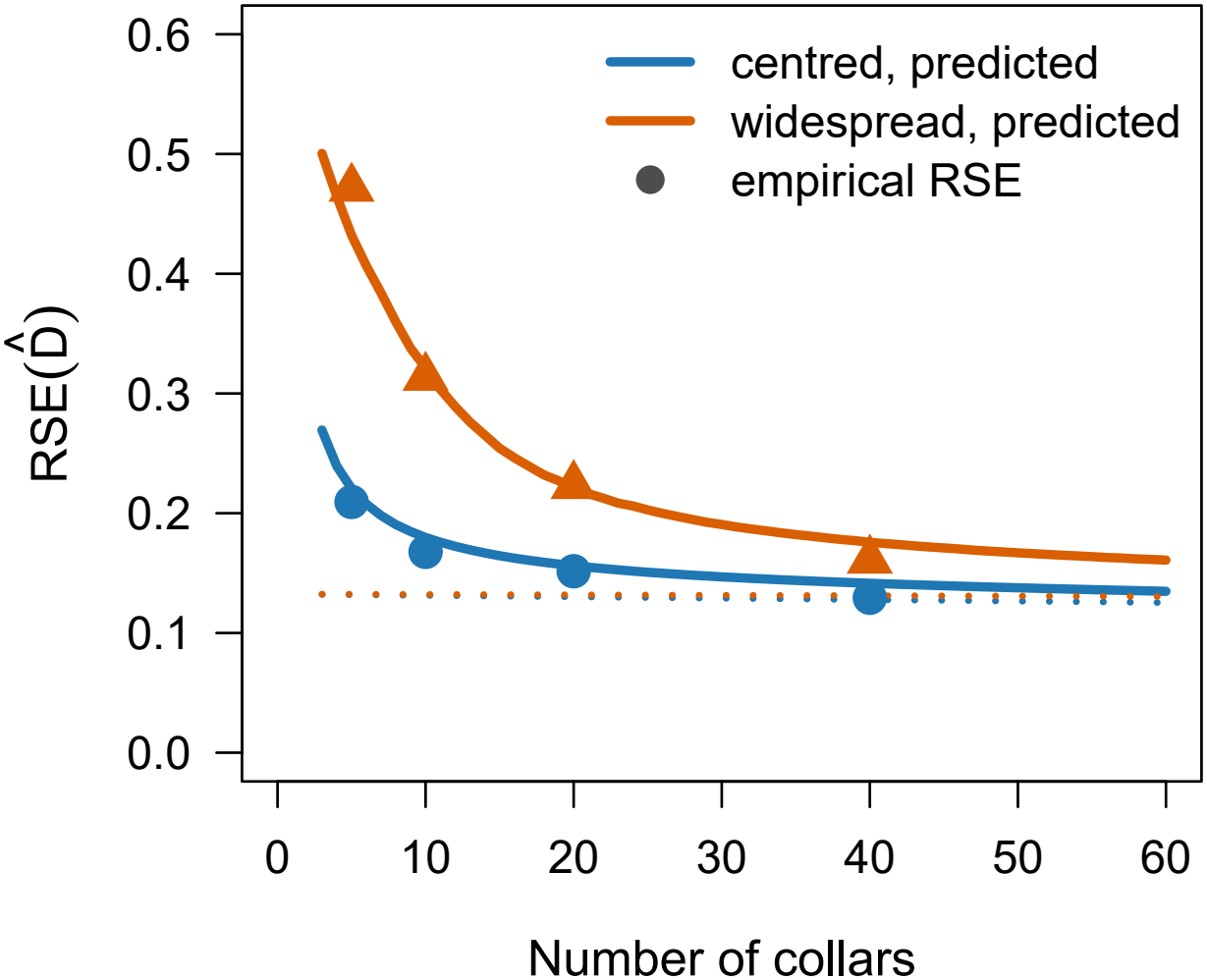
Predicted precision of 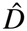 for calibrated cue counts. Predicted RSE 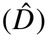 against number of collars for the design of Appendix S4: Table S1 (81 cameras, *σ* = 8, *D* = 53.3, uniform AC), with centred (blue) and widespread (orange) deployment; the dotted horizontal lines show the unmarked-count term alone; points are the empirical RSE of 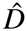 (SD/mean over replicates) in the simulations of Appendix S4: Table S1 (circles centred, triangles widespread). Predicted and empirical RSE for 20 settings are compared in Appendix S4: Fig. S1.

## Discussion

Our likelihood-based model builds on the work of Margenau et al. (2022) and Whittington et al. (2025a) for data that combine telemetry and sighting data. It is substantially faster to fit than Bayesian versions, and this encourages exploration of alternative models for the detection process. Variance estimates were improved by not assuming independence between the calibration sample and total counts. The overdispersion of counts relative to a Poisson distribution requires explicit correction in the maximum likelihood sighting model, but we provide a fast analytical method.

We therefore expect the implementation in R to find wide application. We caution that the method relies on the representativeness of the calibration sample, and SECR is more efficient when DNA sampling is feasible or all individuals carry natural marks that allow them to be identified visually.

We use the distinctive term ‘telemetry-calibrated cue counts’ for the present method as it differs substantially from ‘generalised spatial mark-resight’ (Whittington et al., 2018) and ‘spatial mark-resight’ (Efford & Hunter, 2018). The latter methods are based on SECR, in which the marked animals are a sample spatially filtered from the population by the detection process, and the size of the marked sample informs the density. In our method there is no information on density in the size of the marked sample. Rather, density is estimated from a disjunct sample of cues. This distinction from SECR has consequences for study design and for the effect of individual heterogeneity on the density estimates, as discussed below. Eq. 8 formally resembles camera-trap distance sampling in which the denominator, the expected number of cues per unit density, is estimated from a model fitted to observed distances (Howe et al., 2017; Morin et al., 2022).

### Unidentified marked cues

The likelihood includes the probability *q* that a cue from a marked animal is identified. It can be estimated only if the data include the number *T*^*m*^ of cues from marked animals that were not identified. This arises naturally when scoring is a two-stage process: first decide whether the animal in a detection carries a collar, then match the cue to the telemetry record of a marked animal. Cues that remain unmatched at the second stage form *T*^*m*^, and *q* < 1. The Banff study used a different protocol: a cue was scored ‘marked’ only if the bear could be identified by matching the photograph to a radio signal (Whittington et al., 2025a). Cues showing a visible collar that could not be matched were scored ‘unmarked’ rather than ‘unidentified marked’, because without an identity we could not know whether the collar was active, and cues of bears with inactive collars were unmarked by definition. *T*^*m*^ is therefore empty, and the model implicitly takes *q* = 1 for cues in the period of availability. In every case the scoring protocol must be applied consistently with the definition of availability.

### Representativeness of calibration sample

Telemetry frees the method from assumptions about the spatial distribution of the calibration sample. However, the calibration sample is assumed to be representative of the population with respect to the expected number of cues per individual, which depends on *a*_0_ = 2*πλ*_0_*σ*^2^. Individual variation in *a*_0_ is partly buffered by compensatory, reciprocal variation in *σ* and *λ*_0_, as in SECR (Efford & Mowat, 2014; Murphy et al., 2019). However, it is common for some variation to remain.

Our Banff example is a case in point. Males and females differed significantly in their estimated detection parameters, and the variation in *λ*_0_ and *σ* was only partly compensatory. Bears were probably not collared in proportion to the putative population sex ratio so we fitted a model with the sex ratio fixed on the basis of external evidence, an approach also used by Whittington et al. (2025a). Results for a range of sex ratios indicate the extent to which the estimate depends on that input. Another approach, that we have not explored, is to collect and model information on the sex of unmarked cues, even if this is incomplete (Murphy et al., 2019).

In capture–recapture, individual heterogeneity causes bias because the captured sample is dominated by the more trappable animals, causing negative bias in the estimated population size or density (Otis et al., 1978). The bias may be erased, at least in principle, by modelling the variation as a function of known covariates. In telemetry-calibrated cue counts the calibration sample also may differ from the population, but the direction and magnitude of the difference is not predictable from the model. Thus modelling is ineffective for eliminating any bias. Specifically, identifying a sex difference in the expected number of cues at Banff revealed a problem but did not solve it. The estimate of density ultimately depends either on a strong assumption that the sex ratio of the calibration sample matched the population, or that the population sex ratio is known from external evidence.

Unmodelled individual heterogeneity causes the negative relative bias of capture–recapture estimates to increase with the CV of detection probability (Cormack, 1966; Efford & Mowat, 2014). A parallel effect is apparent with telemetry-calibrated cue counts when collaring favours animals with high *a*_0_. If the chance of an animal being collared is proportional to *a*_0_ then the mean of *a*_0_ among the collared animals would exceed the population mean by the factor 1 + CV(*a*_0_)^2^, and density would be underestimated by the reciprocal of that factor.

### Other assumptions

The count model assumes that the number of cues of an individual at an active camera, given its AC, is Poisson with mean depending on distance and possibly covariates. Extra-Poisson clumping of cues (e.g., negative binomial) is not allowed. The analytic *ĉ* allows for the clustering of an animal’s cues at nearby cameras, because they share one AC, but not for clumping beyond that. In simulations, confidence-interval coverage of the count model declined when clumping was strong (Appendix S2). This motivated a binary-data model (Appendix S2). It kept nominal coverage, but it estimates a density that falls below the cue-weighted density when density is patchy and detections saturate, and it gave no gain in precision.

The analytic *ĉ* allows for clumping of cues within animals, and *ĉ*_*p*_ for some extra variation among cameras, but neither represents differences among cameras that the model omits; if such differences are present, intervals for detection parameters, and AIC differences among models of detection, may be too optimistic.

### Study design

Good design supports an unbiased and precise estimate of population density; we consider each aspect in turn.

#### Unbiased estimates of density

In SECR the spatial scale of detection *σ* is estimated from re-detections on the detector array, and for unbiased estimation the array must be both large enough and not too sparse (Royle et al., 2014; Efford & Boulanger, 2019). These constraints do not apply in telemetry-calibrated cue counting because *σ* is estimated by telemetry, which removes the main motivation for clustering detectors (cf Clark, 2019).

A population will usually be concentrated in parts of the study area. Selectively placing cameras in those parts would result in a biased estimate of density. Bias can be avoided at the design stage by deliberate, spatially representative, sampling of the entire region of interest. Placing one camera in each cell of a systematic grid is an effective way to achieve spatial representativeness (e.g., Boulanger et al., 2018). This may be complemented by a model-based approach, using a habitat-covariate model to infer non-uniform density across the region. However, density modelling is error-prone, especially with sparse data and weak habitat covariates, so we do not recommend it as a substitute for spatially representative sampling.

#### Precision

The main design variables affecting precision are the number of telemetered individuals, their location relative to the detector array, and the sampling effort (number of detectors and duration of sampling).

Our formulation leads to an approximate formula for the precision of the density estimate that is useful when designing studies. The precision of density estimates has two components corresponding to the number of unmarked cues and the calibration parameter Λ (Eq. 10).

Increasing the number of collars improves the estimate of Λ, which is highly beneficial when CV 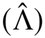 is a large component of RSE 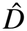. Deployment of telemetry on animals close to the detectors is also highly advantageous for estimates of Λ (e.g., Fig. 4 and Appendix S4).

Extra effort affects the two components of RSE 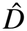 differently. More occasions, or more detectors in the same area, increase the number of cues per animal but not the number of animals. The calibration RSE component, which rests on the collared animals’ cues, falls in inverse proportion to the square root of effort. The RSE component due to unmarked cues barely changes, because cues from one animal are clustered and the information they carry about density is limited by the effective number of individuals sampled (Appendix S4). Enlarging the area samples more animals and reduces the unmarked RSE component approximately in inverse proportion to the square root of area.

## Acknowledgments

Funding for the initial development of estimators was provided by the Trans Mountain Pipeline Legacy Trust as overseen by Parks Canada, BC Parks, and other environmental organizations. Tracy McKay (Parks Canada, Jasper National Park) provided data used for initial model development; we thank her for that and for discussion of field methods and data handling. We used Sonnet 5.5 (Anthropic), through Claude Code, to help write and test the code for this model and draft much of the theoretical and study design sections.

## Appendix S1. Analytic variance inflation factor

In the quasi-likelihood used for unmarked cues the logarithm of the Poisson factor is divided by *ĉ* = Var(*T*)/E(*T*), where *T* is the pooled count of unmarked cues. Efford & Hunter (2018) estimated *ĉ* by simulating data at the fitted parameters; here we derive it for the ‘sighting-only’ models of ‘secr’ (Efford, 2026), in which all animals are marked before the survey, for ‘count’ and binary ‘proximity’ detectors. In ‘secr’ the calculation is requested with `details = list(chatmethod =` “`analytic`”).

### Sighting-only models: count detectors

Consider cells *c* = (*k, s*), a camera-occasion, with hazard *h*_*c*_ (**x**) for an animal centred at **x**, and *L*(**x**) = ∑_*c*_ *h*_*c*_ (**x**). The moments of the pooled count derived here for count detectors are also the starting point for the telemetry-calibrated cue counts of the main text, where the cues of the collared animals are removed from the pool; the variance after that removal is described in the last subsection. The *n*_*u*_ unmarked animals have AC independent and identically distributed with distribution *u*(**x**) over the region, independent of *n*_*u*_, which is either Poisson with mean 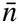 or fixed at 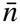. Write E_*u*_ and Var_*u*_ for the mean and variance over *u*, and 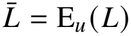. Given its AC, the numbers of cues of an animal in the cells are assumed to be independent Poisson variables with means *h*_*c*_ (**x**), so that the total number of cues *Y* has E(*Y* | **x**) = Var(*Y* | **x**) = *L*(**x**). The cues of one animal then have

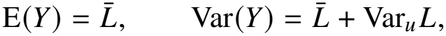

by the law of total variance. (If the counts were overdispersed given the AC, with Var(*Y* | **x**) = *φL*(**x**) and *φ* > 1, the first term would be 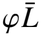 and *ĉ* would be larger; the calculation here does not allow for this.) For 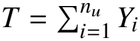

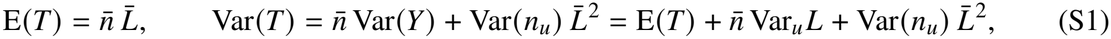

and *ĉ* = Var(*T*)/E(*T*). For Poisson 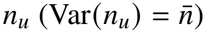 this gives Var(*T*) = *J*_1_ + *J*_2_, the moments used in the main text for the compound Poisson total, where *J*_1_ = ∫*D*(**x**) *L*(**x**) *d***x** and *J*_2_ = ∫ *D*(**x**) *L*(**x**)^2^ *d***x**, because 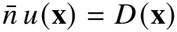 and so E(*T*) = *J*_1_ and 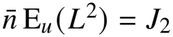. For fixed *n*_*u*_ it gives 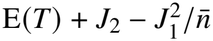, the fixed-*N* form.

### Sighting-only models: binary detectors

With binary detectors a cell is positive with probability 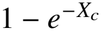, where *X*_*c*_ = ∑_*i*_ *h*_*c*_ (**x**_*i*_) is the summed hazard of the animals present, and *T* = ∑_*c*_ *B*_*c*_ is the number of positive cells, *C* in all. Let 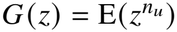 be the probability generating function of *n*_*u*_. Because the animals are independent given *n*_*u*_,

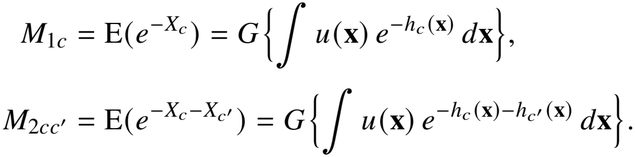

Then Pr(*B*_*c*_ = 0) = *M*_1*c*_ and 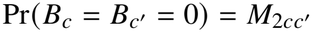, so E(*B*_*c*_) = 1 − *M*_1*c*_, Var(*B*_*c*_) = *M*_1*c*_ (1 − *M*_1*c*_) and, for *c* ≠ *c*^′^, 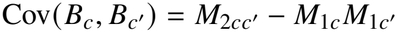 . Summing over cells,

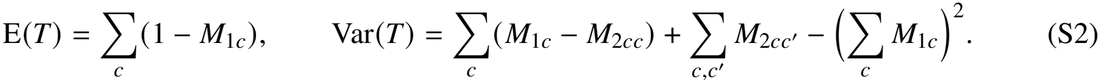

The naive variance, as if the cells were independent with a common probability 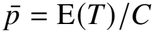, is 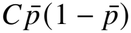, and *ĉ* is the ratio of Eq. S2 to this. The double sum is a single matrix product over cells. In simulations of 40 000 replicates the analytic value agreed within 1% of the simulated value (for example 7.68 against 7.64 for proximity detectors with Poisson *N*).

For Poisson *n*_*u*_,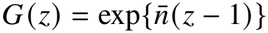, so *M*_1*c*_ = exp{− ∫ *D p*_*c*_ *d***x**} with 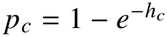, and, because 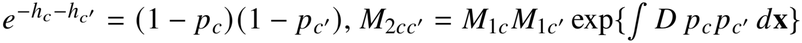. For fixed *n*_*u*_ = *N, G*(*z*) = *z*^*N*^ .

Models with marking occasions are not covered by the analytic calculation in ‘secr’, which stops with an error in those cases.

### Telemetry-calibrated cue counts: removal of the collared animals’ cues

In the main text the unmarked total *T*^*u*^ is the pooled total with the cues of the collared animals removed. Their cues are not known for the pool: they are replaced by their expected values 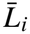 given the animal’s data, so that *T*^*u*^ has mean 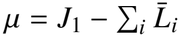. Its variance is estimated by *μ* + *J*_2_ + ∑_*i*_ *v*_*i*_, where *v*_*i*_ = Var{*L* (**x**_*i*_) | data_*i*_ } is the posterior variance of the cues removed for collared animal *i*. The first term is the Poisson variation, the second the clumping of an animal’s cues, and the third the uncertainty in what was removed; dividing by *μ* gives *ĉ* = 1 + (*J*_2_ + ∑_*i*_ *v*_*i*_)/*μ* (main text Eq. 7). For a fixed number of animals *J*_2_ is replaced by 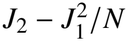, as above. The variance is averaged over where the collars happen to have been deployed, and *J*_2_ is calculated for the whole population, not conditional on the AC of the collared animals; conditioning would drop the collared animals’ share of *J*_2_ and understate the variance. We have not derived this expression formally. It has been checked by simulation (coverage of confidence intervals) and against an independent implementation.

No variance inflation is applied to the unidentified marked cues *T*^*m*^. Given the AC of the collared animals, their cues are independent Poisson counts, so *T*^*m*^ is Poisson; the extra variation in *T*^*u*^ comes from the random number and positions of the unmarked animals, which has no counterpart for a fixed set of collared animals. Uncertainty about the AC of the collared animals inflates the variance of *T*^*m*^ only slightly unless fixes are very few, and we ignore it.

## Acknowledgment

We used Sonnet 5.5 (Anthropic), through Claude Code, to help derive and check the results in this appendix, to write and test the code that evaluates them, and to draft the text.

## Appendix S2. Binary detections and the effect of clustered cues

Sometimes only the presence of a detection is recorded for each camera on each occasion (a ‘camera-occasion’), or the counts are so clustered (repeated photographs at one camera) that it is safer to reduce them to presence or absence than to rely on a Poisson distribution for repeated cues. The unmarked data become *B*_*ks*_ = 1 if at least one unmarked animal was detected at camera *k* on occasion *s*, and *B*_*ks*_ = 0 otherwise. In this supplement we present theory for the ‘binary’ model and use simulation to compare it with the ‘count’ model of the main text. Notation follows the main text. For simplicity we assume all collared animals are identified (*q* = 1). The binary model is experimental and is not available in the current release of ‘secr’ (Efford, 2026).

The binary model is non-linear at two levels, the detections of each individual (a camera-occasion that already records a detection gains nothing from further cues of the same animal) and the combination of individual detections (cues of different animals can no longer simply be added).

An animal with AC at **x** is detected at camera *k* on occasion *s* with probability

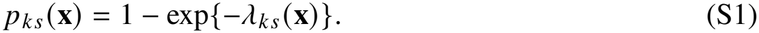

Assuming as in the main text that animals form a Poisson process, the animals that produce at least one detected cue form a thinned Poisson process with intensity *D*(**x**) *p*_*ks*_ (**x**). Removing the collared animals as in main text Eq. 4, but now in terms of detection probabilities and not cue rates, the expected number of unmarked animals detected at camera-occasion (*k, s*) is

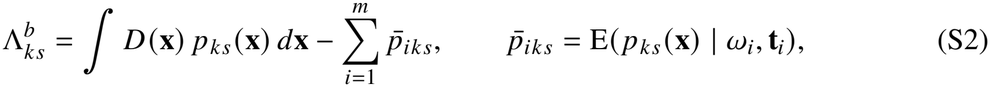

and 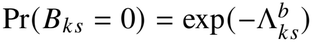. If cues were independent events, the probability of no detection would instead be

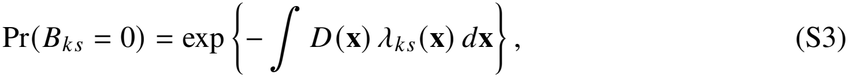

where *λ*_*ks*_ (**x**) is the expected number of cues at camera *k* on occasion *s* from an animal with AC at **x** (defined in the main text). This overstates the probability of a detection, because cues from the same animal are not independent: the total number of cues is compound Poisson, with the *J*_2_ term of the main text. The two expressions agree only when cues are rare (*λ*_*ks*_ ≪ 1). Subtracting the cue rates of the collared animals instead of their detection probabilities has a similar effect: it over-subtracts where a collared animal is near a camera, and biases 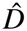 upwards.

The total number of camera-occasions with an unmarked detection, *T*^*b*^ = ∑_*k,s*_ *B*_*ks*_, has mean

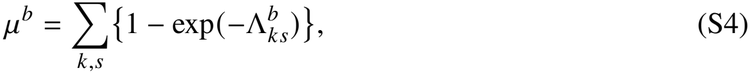

The unmarked data therefore enter the likelihood only through *T*^*b*^. As in the count model, we use the Poisson density Pois(*T*^*b*^; *μ*^*b*^) as an approximate likelihood for *T*^*b*^ (a quasi-likelihood), and allow for the fact that the variance of *T*^*b*^ is not equal to its mean by dividing the log-likelihood by a variance inflation factor *ĉ*^*b*^ = Var(*T* ^*b*^)/*μ*^*b*^, which also inflates the variances of the estimates by *ĉ*^*b*^ . The factor is found in the same way as in the main text. Write *c* = (*k, s*) for a camera-occasion, 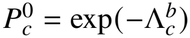 for the probability that it is empty, and 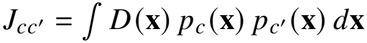 for the expected number of animals that could be detected at both *c* and *c*^′^. Two camera-occasions are positively correlated because they share animals: 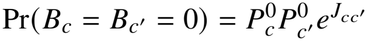, so 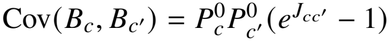. Summing over camera-occasions,

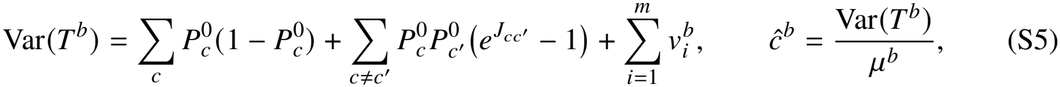

where 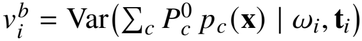 is the uncertainty in what is removed for collared animal *i*. The three terms correspond to independent variation, to clumping through shared animals (the counterpart of *J*_2_) and to the uncertainty in the removal (the counterpart of ∑_*i*_ *v*_*i*_). The second term is the largest in our simulations (80–87% of the variance, for widespread and centred collars respectively), and the third is negligible (≪ 1%). As for the counts, *ĉ*^*b*^ is computed at the fitted parameters in a second pass and held fixed, and 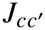 is replaced by 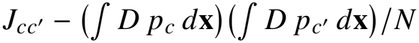 if the number of AC is fixed at *N*.

Replacing the number of unmarked cues at each camera-occasion by a binary value has positive and negative consequences for the performance of the method. The main benefit is robustness to mis-specification of the distribution of cues per animal. The main problem arises when AC are concentrated in patches and cameras saturate locally (see simulations). Also, the relationship between *T*^*b*^ and *D* is not proportional, so the closed form 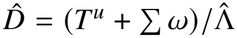 of main text Eq. 8 does not carry over.

### Simulation results

We fitted the binary model, programmed in RTMB (Kristensen, 2026) to the simulated data of the main analysis (Table S1, binary fits; compare the count fits in Table 2 of the main text). Relative bias is relative to the global density *D*, the mean of the density surface over the mask; the last column is coverage of the 95% interval for the replicate-specific local density *D*_cw_ (defined in the main text), as for counts. With 53.3 AC per ha the masked area (4.41 ha) held an expected 235 AC. Collared animals were sampled either with probability proportional to their probability of detection (centred deployment) or at random from all animals (widespread deployment).

**Table S1:** Binary simulation results.

| Habitat | Deployment | Valid | RB($\hat{D}$) (SE) | RSE($\hat{D}$) | COV | Adjusted |
|---|---|---|---|---|---|---|
| uniform | centred | 1000 | 0.045 (0.005) | 0.150 | 0.930 | 0.930 |
| clumped | centred | 1000 | −0.088 (0.010) | 0.188 | 0.694 | 0.968 |
| uniform | widespread | 1000 | 0.050 (0.007) | 0.204 | 0.939 | 0.939 |
| clumped | widespread | 996 | −0.126 (0.010) | 0.223 | 0.725 | 0.913 |

### Uniform AC

The binary estimates were biased upwards by 4.5% (centred deployment) and 5.0% (widespread deployment), compared with 1.1% and 3.4% for counts, with coverage 93–94%.

Relative standard errors were similar for the two methods, so binarising neither cost nor gained precision. The bias in both methods has the same source in part, the ratio effect described for simulations in the main text: 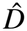 is approximately inversely proportional to 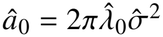, which is estimated from the collared animals alone, and noise in *â*_0_ biases 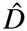 upwards by approximately CV(*â*_0_)^2^. For counts this accounts for the whole bias: with *λ*_0_ and *σ* fixed at their true values the bias fell to +0.5% and +0.4%. For binary data it accounts for less: the bias with the parameters fixed was +4.2% and +2.6% (400 replicates, against +5.0% and +5.5% with the parameters estimated). The rest arises from the nonlinearity of *μ*^*b*^ in *D* and in what is removed. *μ*^*b*^ is concave in *D*, so 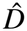 is a convex function of the observed number of positive camera-occasions; and the realised removal of the collared animals, which varies between samples (more when collars are centred on the cameras), enters through an exponential. A calculation that solves the estimating equation for 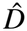 over simulated populations, without fitting, reproduces the bias at the true parameters (+3.7% and +1.7%). The count model is linear in both and has neither effect.

**Table S2:** Binary simulations with varying density.

| AC in mask | Valid | RB(*D̂*) (SE) | RSE(*D̂*) | COV | Saturation |
|---|---|---|---|---|---|
| 157 | 1000 | 0.019 (0.006) | 0.193 | 0.951 | 0.323 |
| 235 | 1000 | 0.033 (0.005) | 0.151 | 0.943 | 0.513 |
| 314 | 1000 | 0.038 (0.004) | 0.137 | 0.934 | 0.655 |
| 392 | 1000 | 0.033 (0.004) | 0.133 | 0.968 | 0.755 |
| 588 | 1000 | 0.026 (0.004) | 0.193 | 0.995 | 0.894 |
| 784 | 1000 | 0.034 (0.004) | 0.350 | 1.000 | 0.955 |
| 980 | 984 | 0.050 (0.005) | 0.733 | 1.000 | 0.982 |

### Clumped AC

The binary estimates were 8.8% (centred) and 12.6% (widespread) below *D*, whereas the count estimates were 1.1% below and 1.9% above. Coverage of *D*_cw_ was 96.8% and 91.3% (counts 95.5% and 95.3%); coverage of *D* itself was low for both methods (binary 69% and 73%, counts 66% and 80%). The shortfall arises from saturation acting together with patchy density. In a dense patch an extra animal adds little to the number of positive camera-occasions, and a model with homogeneous density reads the saturated patches as lower density. Saturation alone does not bias the estimate (Table S2). With homogeneous AC and densities from 35.6 to 222 per ha (157 to 980 AC in the masked area), the proportion of camera-occasions with an unmarked detection rose from 0.32 to 0.98, yet the bias was between +2% and +5% and saturation showed instead as a loss of precision, with the relative standard error rising from 0.13 to 0.73. The shortfall in patchy habitat will depend on the degree of clumping and on density; we have shown it for one clumped surface only.

The size of the shortfall can be predicted without simulation. Let *D*^*\**^ be the homogeneous density for which *μ*^*b*^ (Eq. S4) equals the expected number of positive camera-occasions among the unmarked animals under the true density surface, after removing the collared animals (by their detection probabilities, as above). We use *D*^*\**^ as the target for binary estimates in what follows.

For uniform AC, *D*^*\**^ = *D*_cw_ = *D*. In patchy habitat the shortfall of a binary estimate relative to the count estimate is *D*^*\**^/*D*_cw_. This ratio was 1 for uniform AC and fell as low as 0.23 as the habitat fraction decreased and density increased (Table S3); it was 0.90 and 0.83 for the surface used here.

**Table S3:** Ratio *D*^*\**^ /*D*_cw_ of the density matched by binary data to the local density *D*_cw_ that counts estimate, for random habitat surfaces (mean over up to 200 surfaces per cell; Poisson cues, 20 collars removed by detection probability) at habitat fractions *A* (proportion of the area that is habitat) with collars deployed centred on the cameras or widespread. The ratio is 1 for uniform density. Patch aggregation *p* = 0.5; *D* is the mean density per ha and AC the expected number of activity centres in the 4.41 ha mask.

|  |  | Habitat fraction *A* |  |  |  |  |  |  |  |
|  |  | Centred deployment |  |  |  | Widespread deployment |  |  |  |
| *D* | AC in mask | 0.75 | 0.50 | 0.25 | 0.10 | 0.75 | 0.50 | 0.25 | 0.10 |
|---|---|---|---|---|---|---|---|---|---|
| 17.8 | 78 | 0.79 | 0.60 | 0.45 | 0.24 | 0.99 | 0.96 | 0.90 | 0.72 |
| 35.6 | 157 | 0.99 | 0.93 | 0.74 | 0.39 | 0.96 | 0.89 | 0.78 | 0.60 |
| 53.3 | 235 | 0.97 | 0.90 | 0.74 | 0.39 | 0.94 | 0.83 | 0.68 | 0.50 |
| 106.7 | 470 | 0.89 | 0.75 | 0.57 | 0.33 | 0.86 | 0.68 | 0.49 | 0.35 |
| 213.3 | 941 | 0.75 | 0.54 | 0.39 | 0.25 | 0.72 | 0.49 | 0.33 | 0.23 |

Binary estimates of density in patchy habitat should therefore be regarded as potentially low. A model with density covariates should reduce the effect, but we did not test this.

### Clustered cues

The count model treats the cues of an animal at a camera as a Poisson process, and its variance inflation factor *ĉ* (main text) is derived on that assumption. If cues are clustered, for example because an animal lingers in front of a camera and triggers it repeatedly, the variance of the counts is larger than the model allows. The binary model uses only the presence of a detection, and should be less affected. We tested this by cloning detections (Anderson et al., 1994). An animal ‘visits’ a camera on an occasion a Poisson number of times with mean *λ*/*m*, and each visit yields a cluster of *s* cues, where *m* = *E* (*s*) is the mean cluster size. The expected number of cues is therefore *λ* whatever the degree of clustering, so *D*_cw_ is the same for all levels of clustering, but the variance of the number of cues is *ψ* times the mean, where *ψ* = *E* (*s*^2^)/*E* (*s*). The Poisson case is *ψ* = 1. For integer *ψ* every cluster has *s* = *ψ* cues; for *ψ* = 1.5 clusters had one or two cues, with probabilities 2/3 and 1/3. The probability that an animal is detected at a camera-occasion falls from 1 − exp(−*λ*) to 1 − exp(−*λ*/*m*), where *m* is the mean cluster size, and this was allowed for in the target density *D*^*\**^ for the binary fits. We used *ψ* = 1, 1.5, 2, 3 and 5, with uniform AC, both deployments of collars, and the design of the main simulations (300 replicates per scenario, binary and count fits to the same data). With uniform AC, *D*^*\**^ = *D*_cw_ = *D* at every level of clustering, so the count and binary estimates are scored against the same target. (The binary fits are consistent for this target because *λ*_0_ is estimated from the detections of the collared animals, which are subject to the same clustering.)

Clustering degraded the count estimates (Table S4). The model-based RSE and *ĉ* did not change with *ψ* (RSE 0.15 centred and 0.21 widespread; *ĉ* about 11 and 9), but the CV of the estimates rose from 0.14 to 0.21 (centred) and from 0.22 to 0.53 (widespread), so coverage fell from 96% and 97% to 83% and 76% at *ψ* = 5. Coverage was already below nominal at *ψ* = 2–3 (88–94% centred, 81–86% widespread). With widespread collars, and so a calibration sample that is less representative of the animals near the cameras, the count estimates were also biased upwards, by 3.8% at *ψ* = 1 and 16% at *ψ* = 5.

**Table S4:**
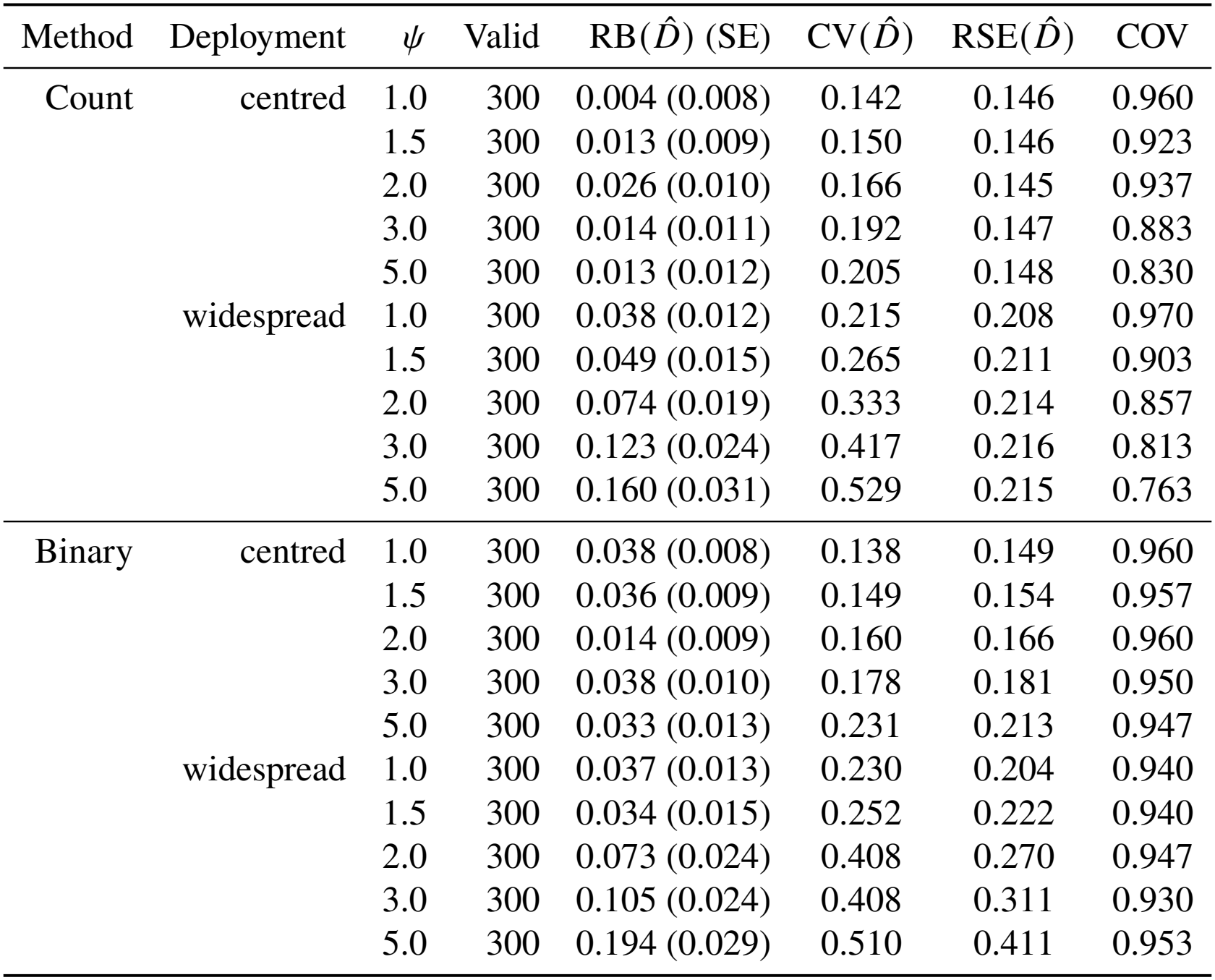
Simulation results for clustered cues (cloning). *ψ* is the ratio of the variance to the mean of the number of cues from an animal at a camera (*ψ* = 1 for Poisson cues). RB is relative to the true density *D* (= *D*_cw_ = *D*^*\**^ for uniform AC); CV is the standard deviation of the estimates divided by their mean; RSE is the mean model-based relative standard error; COV is coverage of the target.

| Method | Deployment | *ψ* | Valid | RB(*D̂*) (SE) | CV(*D̂*) | RSE(*D̂*) | COV |
|---|---|---|---|---|---|---|---|
| Count | centred | 1.0 | 300 | 0.004 (0.008) | 0.142 | 0.146 | 0.960 |
|  |  | 1.5 | 300 | 0.013 (0.009) | 0.150 | 0.146 | 0.923 |
|  |  | 2.0 | 300 | 0.026 (0.010) | 0.166 | 0.145 | 0.937 |
|  |  | 3.0 | 300 | 0.014 (0.011) | 0.192 | 0.147 | 0.883 |
|  |  | 5.0 | 300 | 0.013 (0.012) | 0.205 | 0.148 | 0.830 |
|  | widespread | 1.0 | 300 | 0.038 (0.012) | 0.215 | 0.208 | 0.970 |
|  |  | 1.5 | 300 | 0.049 (0.015) | 0.265 | 0.211 | 0.903 |
|  |  | 2.0 | 300 | 0.074 (0.019) | 0.333 | 0.214 | 0.857 |
|  |  | 3.0 | 300 | 0.123 (0.024) | 0.417 | 0.216 | 0.813 |
|  |  | 5.0 | 300 | 0.160 (0.031) | 0.529 | 0.215 | 0.763 |
| Binary | centred | 1.0 | 300 | 0.038 (0.008) | 0.138 | 0.149 | 0.960 |
|  |  | 1.5 | 300 | 0.036 (0.009) | 0.149 | 0.154 | 0.957 |
|  |  | 2.0 | 300 | 0.014 (0.009) | 0.160 | 0.166 | 0.960 |
|  |  | 3.0 | 300 | 0.038 (0.010) | 0.178 | 0.181 | 0.950 |
|  |  | 5.0 | 300 | 0.033 (0.013) | 0.231 | 0.213 | 0.947 |
|  | widespread | 1.0 | 300 | 0.037 (0.013) | 0.230 | 0.204 | 0.940 |
|  |  | 1.5 | 300 | 0.034 (0.015) | 0.252 | 0.222 | 0.940 |
|  |  | 2.0 | 300 | 0.073 (0.024) | 0.408 | 0.270 | 0.947 |
|  |  | 3.0 | 300 | 0.105 (0.024) | 0.408 | 0.311 | 0.930 |
|  |  | 5.0 | 300 | 0.194 (0.029) | 0.510 | 0.411 | 0.953 |

Coverage of the binary estimates against *D*^*\**^ remained between 93% and 97% throughout (the Monte Carlo SE of each value is about 1.3 percentage points). The binary RSE rose with *ψ* and tracked the CV of the estimates for centred collars (0.149 to 0.213 against CV 0.138 to 0.231). For widespread collars it fell short of the CV at *ψ* = 2 and 3 (RSE 0.27 and 0.31, CV 0.41), but coverage was not affected. The binary estimates were no more precise than the count estimates: the CV was similar at most levels, differing by less than 15% except at *ψ* = 2 with widespread collars, where it was higher for binary data (0.41 against 0.33). The benefit of the binary model is therefore reliable confidence intervals and not smaller errors. Binary estimates in the widespread scenario were also biased upwards as *ψ* increased (3.7% to 19%), by about the same amount as the counts; fewer positive camera-occasions leave less information, and the same ratio effect applies.

Taken together, the binary model gave no advantage when the variance-to-mean ratio of cue counts was below about 2 (*ψ* ≤ 2, centred scenario), and an advantage in coverage when it was 3–5. How clustered are real cues? The identified counts of the collared grizzly bears give a direct, if limited, measure. We estimated *ψ* in the field data by maximising a likelihood that compared the counts of each collared animal at each camera-occasion to expected counts from the fitted Poisson model (AC normally distributed about the mean of the telemetry fixes). The estimate of *ψ* was 1.35 for the 13 collared bears at Banff in 2015 (95% profile interval 1.25–1.45; bootstrap over animals 1.20–1.45) and 1.25 for the 24 collared bears at Jasper in 2015 (1.10–1.45; bootstrap 1.00–1.50). Both are clearly above 1 (likelihood-ratio tests, *P* < 0.0001), but modest: the repeat events (a second or later event in the same animal, camera and occasion) numbered 17 at Banff against 1.7 expected for Poisson cues, and 4 at Jasper against 0.08. The estimates are likely to be slight overestimates, as any error in the expected counts (AC at the mean fix, a favourite camera) appears as clustering. At these levels the simulations suggest only a modest loss of coverage for counts (92% centred and 90% widespread at *ψ* = 1.5, against 96% and 97% for Poisson cues), and little difference between count and binary estimates. This applies to the collared animals only. The unmarked sightings cannot be examined in the same way, because clustering of cues is confounded with clustering of the animals themselves, and the average number of unmarked cues per positive camera-occasion (1.7–1.8 at both sites) does not itself indicate clustering, as it is also about 1.8 in simulated Poisson data at this density.

## Acknowledgment

We used Sonnet 5.5 (Anthropic), through Claude Code, to help write and test the code for the binary model and for the simulations in this appendix, to analyse the results, and to draft the text.

## Appendix S3. Classes and density models

This appendix describes two extensions of the model in the main text that are implemented in the R package ‘secr’ (Efford, 2026): animals of more than one known class (for example sex), and density that varies with location. It also states the prior used for the activity centres of collared animals, which both extensions bear on.

### Classes

Suppose each animal belongs to one of *R* classes, and that the class of every collared animal is known. Class *r* has its own parameters *λ*_0*r*_, *σ*_*r*_ and *q*_*r*_, and so its own cue rate *L*_*r*_ (**x**). The proportion of class *r* among the animals of the population is *π*_*r*_ . In the main text *R* = 1.

#### Collared animals

The factor ℒ_*i*_ for a collared animal (main text Eq. 2) uses the parameters of its own class, and so do its posterior mean 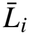 and variance *v*_*i*_. No sum over classes is needed, because the class is known. The factor for the unidentified marked cues becomes

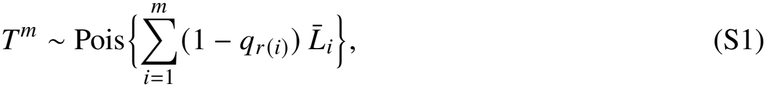

where *r* (*i*) is the class of animal *i*.

#### Unmarked cues

The population as a whole produces

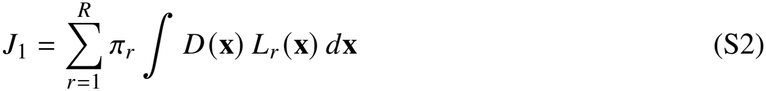

cues in expectation, and the expected number of unmarked cues is 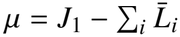 as before (main text Eq. 4). The class proportions *π*_*r*_ therefore enter the likelihood only through the unmarked cues. Removal of the collared animals still needs no model of how collars were deployed, including deployment that favoured one class, because each collared animal is removed at its own estimated cue rate. What is assumed is that the proportions *π*_*r*_ are those of the population, not those of the collared sample. By default ‘secr’ estimates *π*_*r*_, and the estimate comes from the class composition of the collared animals, which assumes that collaring was independent of class; if collaring was biased towards one class (for example sex-biased) *π*_*r*_ should be fixed at an external value. When classes differ in *σ*, the relation *J*_2_ = ∫ *DL*^2^ in the variance inflation factor (main text Eq. 7) becomes the corresponding mixture, 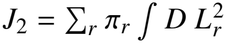. (Checked against the ‘secr’ code, 2026-10-31: *J*_1_ and *J*_2_ average *L*_*r*_ and 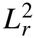 over classes with weights *π*_*r*_, and ∑_*i*_ *v*_*i*_ uses each collared animal’s own class.)

In simulation with sex-specific *σ* and *λ*_0_, with the compensatory structure *a*_0_ = 2*πλ*_0_*σ*^2^ equal for the classes, the estimated density depended little on the assumed *π*_*r*_ (±2% over a wide range of sex ratios in the RTMB implementation; about 10% when *λ*_0_ was free to differ). Differences in *σ* estimated between classes should be read with caution, because variation in *σ* among individuals within a class is not modelled and the standard errors are then too small. The class proportions are parametrised by a multinomial logit with class 1 as the reference, *β*_*r*_ = log(*π*_*r*_ /*π*_1_) for *r* = 2, …, *R* (the ordinary logit of *π*_2_ when *R* = 2), and a fixed *π*_*r*_ is a fixed value of these coefficients. The simulation validation was for two classes. For three classes with known membership of the collared animals we checked that splitting one class of the two-class sex data into two classes with identical parameters changes the log-likelihood only by the multinomial term for the known classes, as it should. Mixtures with more than two classes whose membership is unknown are often poorly identified and are not recommended without checking for local maxima.

#### Difference from the usual use of hcov

In the usual use of the argument `hcov` of `secr.fit` the model is a hybrid mixture model (Efford, 2025), in which the class of an individual may be unknown for some or all of the individuals; the likelihood for an individual of unknown class is a sum over the classes, weighted by their proportions. We do not allow this for telemetry type ‘marking’. Every collared animal must have a known class, and `secr.fit` stops with an error otherwise. A purely latent mixture, with no known classes, is therefore also not available for this type. The animals that are not collared are never identified, so their classes are unknown by design and enter only through the population proportions *π*_*r*_ of the unmarked cues (Eq. S2). Users who are familiar with hybrid mixture models should not expect classes that are partly unknown among the collared animals to be handled by summing over classes.

### Density that varies with location

Let log *D*(**x**) = *β*_0_ + ∑_*j*_ *β*_*j*_ *z* _*j*_ (**x**) for covariates *z* _*j*_ defined at every point of the region. The density parameters are *ϕ* = ( *β*_0_, *β*_1_, …). The level *β*_0_ and the coefficients *β*_*j*_ are determined by different features of the data.

#### Level

The total *T*^*u*^ carries the level, through 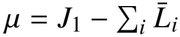 and the factor Pois(*T*^*u*^; *μ*) divided by *ĉ*, exactly as in the main text. Because it pools the counts over all cameras it is not sensitive to how the counts are distributed among them.

#### Pattern of unmarked cues

The factor ℒ_*p*_ of the main text (Eq. 6) is included in the likelihood whether or not density is homogeneous. The counts at individual cameras are less suited to the level. If the counts 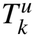 at the cameras were independent Poisson variables with means 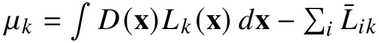, the product 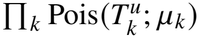 would be a likelihood for all the parameters. We found it to be unsatisfactory. The subtraction of the collared animals’ expected counts 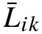 is made at their posterior means, and a Poisson likelihood is nonlinear in its mean. When the collared animals contribute a large share of the cues, *μ*_*k*_ at an individual camera can fall below the true mean or below zero, and the estimate of density is biased upwards. In a simulation with RTMB the ratio of estimated to true density was 1.5 to 2 when the collared animals were a large share of the cues. The remedy is to use the camera counts only to inform the spatial pattern. Conditional on their total 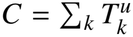, independent Poisson counts are multinomial with probabilities proportional to their means. We use the *population* cue rates 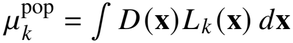, with the collared animals not subtracted, so that

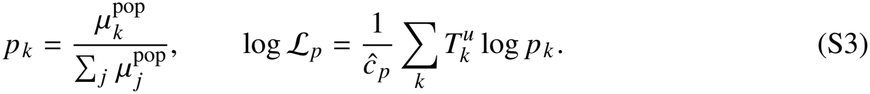

The level of *D* cancels from *p*_*k*_, so Eq. S3 informs only the coefficients *β*_*j*_ ( *j* ≥ 1) and, through *L*_*k*_, the detection parameters. For homogeneous density there are no *β*_*j*_ and ℒ_*p*_ informs only *θ*, through camera covariates and truncation of detection by the mask; it is constant if neither is present. Because the baseline *λ*_0_ cancels from *p*_*k*_, the likelihood equation for *λ*_0_ is the same as without ℒ_*p*_ and the derived estimate (main text Eq. 8) still holds. The two factors are not the likelihood of independent Poisson counts, since they use different means, and the whole is a composite likelihood. A consequence is that the unmarked pattern reflects *D*(**x**){1 − *ϖ*(**x**)} where *ϖ*(**x**) is the probability that an animal centred at **x** was collared, not *D*(**x**). The bias in *β*_*j*_ is negligible when the collared share is small, but may not be when a large share of the animals near some cameras is collared and *ϖ* varies strongly in space.

The scale *ĉ*_*p*_ = max{1, *χ*^2^/(*K*^′^ − 1 − *n*_*z*_)} is the Pearson dispersion of the camera counts about their fitted shape, where *K*^′^ is the number of cameras with positive expectation and *n*_*z*_ the number of *β*_*j*_ with *j* ≥ 1 (*n*_*z*_ = 0 for homogeneous density). It allows for the positive correlation of counts at nearby cameras, but a single factor does not represent a spatial pattern of correlation, and in simulation the model-based standard errors of the *β*_*j*_ were 25–40% too small. The covariance of the *β*_*j*_ is therefore estimated by a sandwich variance (Huber, 1967; White, 1982; Stefanski & Boos, 2002), in which the inverse information is applied on both sides of an estimate of the variance of the score. Let *g*_*k*_ = *∂* log *p*_*k*_ /*∂ϕ* for the shape coefficients, the subset of *ϕ* other than *β*_0_, and let 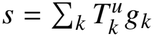 be the score. The counts of unmarked animals form a compound Poisson process, with covariance

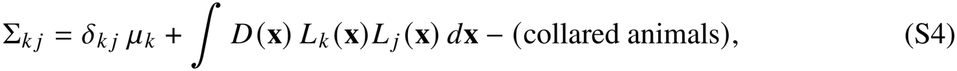

in which the second term is the covariance due to animals that give cues at both cameras (with *L*_*k*_ averaged over classes as in Eq. S2, so that the product is taken within an animal’s class), and the term ‘collared animals’ removes their share, because they are not among the unmarked animals. In ‘secr’ the removed term is 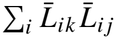, the product of the posterior means, not ∑_*i*_ *E*_*i*_ [*L*_*k*_ *L* _*j*_ ], so the removal is approximate, and *μ*_*k*_ in the first term has the collared animals’ expected cues subtracted. If the resulting variances are not positive, or the sandwich cannot be evaluated, the collared animals are not removed from Σ. Then Var(*s*) = *g*^′^Σ*g*, and

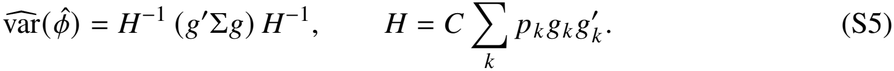

This is a model-based sandwich, conditional on the other parameters. It applies to the shape coefficients; for homogeneous density the standard errors of *θ* come from the model-based information with *ĉ*_*p*_. In 800 simulated data sets from the RTMB implementation (100 for each of 8 settings with 5–20 collars) the ratio of the mean sandwich standard error to the standard deviation of the estimate was 0.9 to 1.0, and the coverage of 95% intervals was 93% pooled, against 88% for the model-based errors.

#### Local density (cue-weighted mean)

With a density model, the mean of *D*(**x**) over the region depends on extrapolation to places where the cameras sample little, and it is a convex function of the estimated coefficients, so it is biased upwards in small samples (we found biases of 5–12% with 20–40 collars, reduced to 2–3% when the *β*_*j*_ were fixed at their true values). With a density model we therefore report as the primary density estimate the local density *D*_cw_, the mean of *D*(**x**) weighted by the expected cues *L*(**x**) of an animal centred at **x** (summed over detectors and occasions):

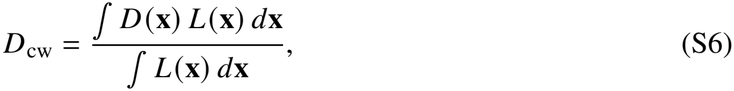

in which *L* =∑_*r*_ *π*_*r*_ *L*_*r*_ when there are classes. It is the mean of the density at the activity centres of the animals that generate the cues, and equals *D* for a homogeneous model, or for a model in which density varies only between sessions. It is the ‘local density’ of Efford & Fletcher (2025) and, like that quantity, is the density where the cameras actually sample. The simulations of the main text score coverage against Eq. S6 evaluated for the true density surface and the true detection parameters of each replicate. In `secr`, `derived()` returns *D*_cw_ as the `D` row. Its standard error is obtained from the variance matrix of the coefficients by the delta method. In simulation (20 and 40 collars, 100 replicates per setting) its bias was 0 to 3% and the ratio of standard error to standard deviation 0.9 to 1.0. The mean density over the region, and densities of subregions, are conditional on the model extrapolating correctly and should be reported with that caveat.

### Prior for the activity centres of collared animals

The integral for a collared animal (main text Eq. 2) needs a prior for its activity centre. The activity centres of the collared animals have density proportional to *D*(**x**)*ϖ*(**x**), in which *ϖ* is unknown. We use a uniform prior over the region. The alternative, a prior proportional to *D*(**x**), would build in the dependence of collaring on density that the removal of the collared cues was designed to avoid, and *D*(**x**) is estimated from the same data. The user may instead supply a covariate that defines the prior intensity (in ‘secr’, a mask covariate named ‘marking’).

For animals with several fixes the posterior is insensitive to the prior, because the fixes locate the activity centre to within a distance of the order of 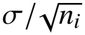, usually much less than the distance over which *Dϖ* varies. The prior matters for collared animals with few or no fixes, for which the posterior rests mostly on the detection history. An animal that was never detected and has no fixes has a posterior proportional to Pr(*ω*_*i*_ = 0 | **x**) times the prior, which under a uniform prior places it away from the cameras, and its removed cue count 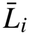 is correspondingly small. Estimates are therefore sensitive to the prior mainly when collared animals without fixes are common, when deployment is strongly biased in space relative to the camera array, or when *D*(**x**) is steep over the scale of a home range. This has been checked only for collaring that depended on the overall probability of detection, where it caused no bias. It has not been examined for strongly location-biased deployment, or for the effect of changing the prior; analyses with such data should be repeated with a plausible alternative prior to show how much the estimate depends on it.

## Acknowledgment

We used Sonnet 5.5 (Anthropic), through Claude Code, to help write and test the code for classes and density models, to run the simulations that checked them, and to draft the text of this appendix.

## Appendix S4. Study design

This appendix concerns the precision of the density estimate. It derives the approximate formula for 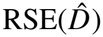 in the main text (Eq. 10). The formula can be used to choose the number of collars and the layout of a study. We start with the expected counts of cues. We then give the two components of the predicted RSE, from unmarked cues and from calibration of the cue rate, and the effective number of individuals. A coarse approximation follows. We report simulations by number of collars and compare the predicted RSE with the empirical RSE. Last, we note limitations on use and describe the functions in the R package ‘secrdesign’ (Efford, 2026) that carry out the calculations.

### Expected counts

Let *L*(**x**) = *S*∑_*k*_ *λ*_0_ exp(−*d*_*k*_ (**x**)^2^/2*σ*^2^) be the expected number of cues from an animal centred at **x** in *S* occasions, and *J*_1_, *J*_2_ as in the main text. The *m* collared animals have activity centres with probability density *w*(**x**) over the mask. For widespread deployment *w* ∝ *D*. For centred deployment, the choice used in our simulations, *w* ∝ *D*(**x**) (1 − exp(−*L*(**x**)/*S*)), the probability of detection in one occasion. The expected cues of the collared animals are *C* = *m* ∫ *w*(**x**) *L*(**x**) *d***x**, and the expected counts of the three kinds of cue are

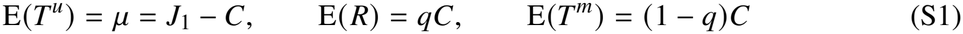

for unmarked, identified marked and unidentified marked cues. These are the analogues of *n* and *r* in Efford & Boulanger (2019): *μ* carries the information about the population and *R* (or *C*) the information about the cue rate of an animal. The expected number of collared animals detected at least once, *m* ∫ *w*(**x**)(1 − *e*^−*L*(**x**)^) *d***x**, is also useful: an expected number below about three is a warning that the fit may fail.

### Predicted RSE

The first term of main text Eq. 10 is the variance of the unmarked total divided by 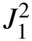. With *ĉ* = 1 + (*J*_2_ + *V*_*s*_)/*μ* (main text Eq. 7, *V*_*s*_ = ∑_*i*_ *v*_*i*_ approximated from the number of telemetry fixes per collar, *n*_*fix*_, as *m* ∫ *w*(**x**) |*∇L*(**x**) |^2^*σ*^2^/*n*_*fix*_ *d***x**),

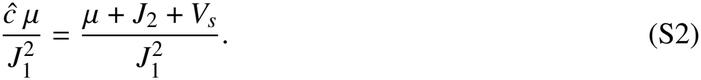

Both *J*_1_ and the numerator are properties of the population and the cameras, and almost independent of the number of collars: in the scenarios of Table S1, *ĉμ* was between 3600 and 3900 for 5 to 40 collars, and the first term gave a floor of RSE 0.13. Collar number therefore acts through the second term.

### Effective number of individuals

The first term of main text Eq. 10 can be split into three parts,

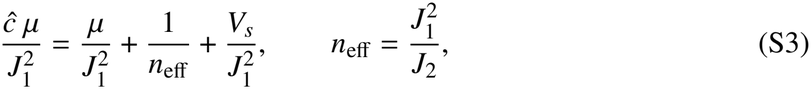

where *J*_2_ = ∫ *D*(**x**) *L*(**x**)^2^ *d***x**. The first part is the Poisson variation in the number of cues, which falls as more cues are expected, and the third is small. The second part arises because cues from one individual are clustered: they share an activity centre. It depends on the number of individuals and not on the number of cues. *n*_eff_ is an effective sample size in the sense of Kish (1965), for individuals weighted by their expected numbers of cues. It equals the number of individuals when all have the same expected number of cues, and is smaller when they differ, as they do among individuals at different distances from the detectors. It plays the role of *n*, the number of individuals detected, in the RSE of conventional SECR, but unlike *n* it is weighted by the expected cues and is never observed.

For the design of Table S1, *n*_eff_ is 65, compared with E(*n*_*d*_) = 78, and 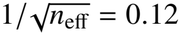 is close to the floor of 0.13 for the first term. More occasions multiply the expected cues of every individual by the same factor, but *n*_eff_ is unchanged (65 for 5 to 40 occasions, while E(*n*_*d*_) rises from 78 to 95). More detectors in the same area have much the same effect (59 with four times as many detectors). Enlarging the area samples more individuals, and *n*_eff_ increases in proportion to the area (238 for a fourfold larger array). Extra effort within the same area therefore reduces the calibration term, through the collars’ cues, but not the floor set by *n*_eff_.

### Coarse approximation

Efford & Boulanger (2019) found that 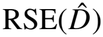 in spatial capture–recapture is close to 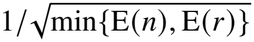, where *n* is the number of animals detected and *r* the number of recaptures. A similar rough form can be written for calibrated cue counts. Let *n*_*d*_ be the number of animals, collared or not, that would be detected at least once. Unlike *n* in SECR, *n*_*d*_ is never observed, because the unmarked animals are not identified; only its expectation E(*n*_*d*_) = ∫ *D*(**x**) (1 − *e*^−*L*(**x**)^) *d***x** is used, computed from *D, λ*_0_, *σ*, the detector array and the survey effort. This is the quantity returned by `Etcc` (and computed by `secrdesign::Enrm` for ordinary SECR). Replacing the first term of main text Eq. 10 by 1/E(*n*_*d*_), and the calibration term by 1/*C*, gives

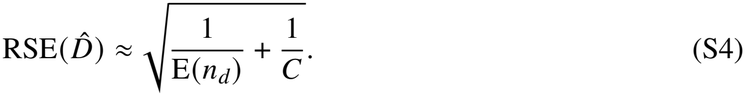

This coarse form shows the two sources of information as in Efford & Boulanger (2019), but it is approximate. In the 20 settings of Table S2, 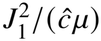, the inverse of the first term, was between 0.65 and 0.82 of E(*n*_*d*_), and the coarse RSE was between 0.71 and 1.13 of the empirical RSE (0.82–1.13 for centred and 0.71–0.99 for widespread deployment). It is lowest for few widespread collars, where 1/*C* understates the mean of 1/*R* (next subsection).

### Calibration term

If the collared animals’ counts are Poisson and their activity centres known, the Fisher information about log Λ is the expected number of collar cues and 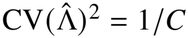. We checked this by computing the delta-method variance of the mean cues per animal from the expected information matrix for (log *λ*_0_, log *σ*), including 2(*n*_*fix*_ − 1) information per collar about log *σ* from the fixes; the result differed from 1/*C* by less than 2% in every setting because the fixes determine *σ* almost exactly. The information about Λ is unaffected by *q*: the information about *q* is orthogonal to that about *λ*_0_ and *σ*, so unidentified marked cues calibrate Λ as well as identified ones (not tested for *q* < 1).

The expected number of collar cues is an average over where the collars happen to be. With few or widespread collars the realised number is very variable and *E* (1/*R*) > 1/*E* (*R*). We therefore take the mean of 1/*R* over random sets of *m* activity centres drawn from *w*(**x**), with *R* ∼ Poisson(∑ _*i*_ *L*(**x**_*i*_)) and sets with no cues excluded (the fit would fail for them; their proportion is reported). With 5 widespread collars 13% of sets had no cues and 1.6 collared animals were expected to be detected. Replacing 1/*E* (*R*) by *E* (1/*R*) moved the ratio of predicted to simulated RSE for widespread deployment from 0.73, 0.83, 0.92, 1.07 to about 0.93, 1.02, 0.99, 1.09 for 5, 10, 20 and 40 collars.

### Simulations

Table S1 gives the simulations by number of collars (5, 10, 20, 40; uniform and clumped AC; centred and widespread deployment; 1000 replicates). Table S2 compares the prediction with the empirical RSE of 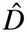 (the SD of the estimates divided by their mean, over valid replicates) in 20 settings. Efford & Boulanger (2019) took the mean estimated RSE 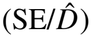 over replicates as simulated precision, and in our simulations the two were close (0.214 and 0.209 for 5 centred collars), but they differ when a few estimates are extreme (0.43 and 0.47 for 5 widespread collars), and the estimated RSE also reflects how well the variance is estimated, which is a separate question (coverage, Table S1). The settings were: the eight uniform-AC scenarios of Table S1 and twelve further settings with 100 replicates each, in which *λ*_0_ (0.2, 0.54, 1.0), *σ* (5, 8, 12), *D* (20, 53, 100 per ha), the number of occasions (5, 10) and the number of collars (10, 20, 40) were varied, with both deployments, on the same camera array (a 9 × 9 grid, spacing 11.25). In all 20, expected *μ* agreed with the median unmarked count and *ĉ* with the median analytic *ĉ* to within a few percent. The ratio of predicted to simulated RSE ranged from 0.92 to 1.23 (Fig. S1); 0.93–1.09 for widespread deployment. Centred deployment was over-predicted by up to 23% in the new settings, most at low *λ*_0_ and low density, where collars carry the largest share of cues. We do not know why, and the prediction is therefore conservative for design. The empirical RSE from 100 replicates has a sampling error of about 7%, so part of the scatter in the new settings is simulation error.

### Use and limitations

Given the camera array, *λ*_0_, *σ, D* and a target RSE, the number of collars is read from the curve of RSE against *m* (main text Fig. 4). The curve flattens at the floor set by the unmarked-count term, which is lowered mainly by sampling more individuals (a larger area; see Effective number of individuals), not by more occasions or more detectors in the same area. For the design of Table S1 the floor is about 0.13: about 20 centred collars (19 detected) gave a predicted RSE of 0.15, and 40 widespread collars (13 detected) 0.16–0.18. The prediction has been compared with simulation only for homogeneous density, uniform AC, one class of animals, *q* = 1, all collars active throughout, count detectors, and one camera array. It does not allow for clumped AC (the realised surface adds variance: empirical RSE 0.29–0.35 for centred collars in the clumped scenarios against 0.13–0.21 for uniform AC), heterogeneity among animals, clustering of cues beyond that from animals, or collars active for part of the survey.

### Software

The calculations are implemented in two functions of the R package ‘secrdesign’ (Efford, 2026). `Etcc` takes *D, λ*_0_, *σ*, a detector array and mask, the number of occasions, the number of collars and the deployment, and returns, as `Enrm` does for ordinary SECR designs, the expected counts: E(*n*_*d*_), *n*_eff_, *J*_1_, *μ, qC*, (1 − *q*)*C*, the expected number of collars detected and *ĉ*. `RSEtcc` has the same inputs, as `minnrRSE` has those of `Enrm`, and returns the expected counts with the coarse (Eq. S4) and closer (main text Eq. 10) predictions of the RSE and the two components of the latter. The simulations use `secrdesign::run.scenarios`, with the sighting counts now summarised by `nsight`, the total number of identified sightings of marked animals.

## Acknowledgment

We used Sonnet 5.5 (Anthropic), through Claude Code, to help write and test the code for the design calculations and the simulations in this appendix, and to draft the text.

---

**Table S1:** Simulation results by number of collars. RB, RSE, COV and Adjusted as in Table 2; 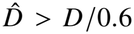 is the proportion of estimates above *D*/0.6; 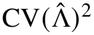 is the squared coefficient of variation of the estimated expected cues per unit density; Collars seen is the mean number of collared animals detected at least once.

| Habitat | Deployment | Collars | Valid | RB($\hat{D}$) (SE) | RSE($\hat{D}$) | COV | Adjusted | $\hat{D}$ > *D*/0.6 | CV($\hat{\Lambda}$)<sup>2</sup> | Collars seen |
|---|---|---|---|---|---|---|---|---|---|---|
| uniform | centred | 5 | 1000 | 0.017 (0.007) | 0.214 | 0.959 | 0.959 | 0.009 | 0.027 | 4.831 |
| clumped | centred | 5 | 1000 | 0.016 (0.011) | 0.219 | 0.780 | 0.949 | 0.036 | 0.032 | 4.809 |
| uniform | centred | 10 | 1000 | 0.009 (0.005) | 0.171 | 0.950 | 0.950 | 0.000 | 0.015 | 9.650 |
| clumped | centred | 10 | 1000 | 0.004 (0.010) | 0.175 | 0.705 | 0.959 | 0.028 | 0.016 | 9.590 |
| uniform | centred | 20 | 1000 | −0.001 (0.005) | 0.146 | 0.937 | 0.937 | 0.001 | 0.008 | 19.161 |
| clumped | centred | 20 | 1000 | 0.000 (0.009) | 0.150 | 0.642 | 0.955 | 0.012 | 0.008 | 19.138 |
| uniform | centred | 40 | 1000 | 0.007 (0.004) | 0.132 | 0.947 | 0.947 | 0.000 | 0.004 | 38.153 |
| clumped | centred | 40 | 993 | −0.005 (0.009) | 0.136 | 0.633 | 0.959 | −− | −− | 37.701 |
| uniform | widespread | 5 | 877 | 0.111 (0.017) | 0.429 | 0.954 | 0.907 | 0.093 | 0.942 | 1.678 |
| clumped | widespread | 5 | 851 | 0.129 (0.020) | 0.419 | 0.877 | 0.898 | 0.125 | 9.387 | 1.611 |
| uniform | widespread | 10 | 981 | 0.053 (0.011) | 0.298 | 0.970 | 0.961 | 0.048 | 0.065 | 3.301 |
| clumped | widespread | 10 | 969 | 0.087 (0.014) | 0.313 | 0.852 | 0.949 | 0.088 | 0.074 | 3.267 |
| uniform | widespread | 20 | 999 | 0.032 (0.007) | 0.212 | 0.950 | 0.950 | 0.009 | 0.079 | 6.607 |
| clumped | widespread | 20 | 996 | 0.038 (0.011) | 0.220 | 0.778 | 0.963 | 0.042 | 0.033 | 6.516 |
| uniform | widespread | 40 | 1000 | 0.016 (0.005) | 0.165 | 0.955 | 0.955 | 0.000 | 0.014 | 13.179 |
| clumped | widespread | 40 | 1000 | 0.008 (0.010) | 0.174 | 0.709 | 0.960 | 0.022 | 0.018 | 13.113 |

**Table S2:** Predicted and simulated precision of 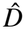 for 20 settings (uniform AC, count fits). Settings 1–8 are the uniform-AC scenarios of Table S1 (1000 replicates); settings 9–20 vary *D* (per ha), *λ*_0_, *σ*, number of occasions and number of collars (100 replicates each, `run_rse_check.R`). Occ. is the number of occasions, *n* the expected number of animals detected, *U* the expected number of unmarked cues, ‘Seen’ the expected number of collared animals detected at least once, *ĉ* the variance inflation of the unmarked total, ‘Coarse’ the RSE from Eq. S4, ‘Predicted’ the RSE from Eq. 10 (`Etcc`, calibration term by Monte Carlo); ‘Ratio’ is Predicted/Empirical; and ‘Empirical’ the SD/mean of 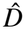 over valid replicates (estimates above 1000 per ha excluded).

| *D* | *λ*<sub>0</sub> | *σ* | Occ. | Collars | Deployment | *n* | *U* | Seen | *ĉ* | Coarse | Predicted | Empirical | Ratio | Valid |
|---|---|---|---|---|---|---|---|---|---|---|---|---|---|---|
| 53.3 | 0.54 | 8 | 5 | 5 | centred | 78 | 435 | 4.8 | 8.8 | 0.205 | 0.220 | 0.209 | 1.05 | 1000 |
| 53.3 | 0.54 | 8 | 5 | 10 | centred | 78 | 401 | 9.6 | 9.5 | 0.166 | 0.180 | 0.168 | 1.07 | 1000 |
| 53.3 | 0.54 | 8 | 5 | 20 | centred | 78 | 333 | 19.3 | 11.2 | 0.142 | 0.156 | 0.152 | 1.03 | 1000 |
| 53.3 | 0.54 | 8 | 5 | 40 | centred | 78 | 196 | 38.6 | 18.3 | 0.129 | 0.141 | 0.129 | 1.09 | 1000 |
| 53.3 | 0.54 | 8 | 5 | 5 | widespread | 78 | 459 | 1.6 | 8.4 | 0.336 | 0.437 | 0.471 | 0.93 | 904 |
| 53.3 | 0.54 | 8 | 5 | 10 | widespread | 78 | 449 | 3.3 | 8.6 | 0.251 | 0.320 | 0.313 | 1.02 | 981 |
| 53.3 | 0.54 | 8 | 5 | 20 | widespread | 78 | 429 | 6.6 | 8.9 | 0.195 | 0.221 | 0.223 | 0.99 | 999 |
| 53.3 | 0.54 | 8 | 5 | 40 | widespread | 78 | 389 | 13.2 | 9.7 | 0.159 | 0.176 | 0.161 | 1.09 | 1000 |
| 53.3 | 0.20 | 8 | 5 | 20 | centred | 64 | 121 | 17.7 | 4.8 | 0.186 | 0.197 | 0.165 | 1.20 | 100 |
| 53.3 | 1.00 | 8 | 5 | 20 | centred | 83 | 627 | 19.5 | 19.6 | 0.127 | 0.143 | 0.141 | 1.02 | 100 |
| 53.3 | 0.54 | 5 | 5 | 20 | centred | 59 | 122 | 18.5 | 5.6 | 0.183 | 0.193 | 0.170 | 1.13 | 100 |
| 53.3 | 0.54 | 12 | 5 | 20 | centred | 104 | 807 | 19.3 | 20.2 | 0.117 | 0.137 | 0.129 | 1.06 | 100 |
| 20.0 | 0.54 | 8 | 5 | 20 | centred | 29 | 39 | 19.3 | 33.3 | 0.204 | 0.223 | 0.181 | 1.23 | 97 |
| 100.0 | 0.54 | 8 | 5 | 20 | centred | 145 | 743 | 19.3 | 9.6 | 0.119 | 0.129 | 0.110 | 1.17 | 100 |
| 53.3 | 0.54 | 8 | 10 | 20 | centred | 84 | 665 | 19.7 | 21.4 | 0.125 | 0.141 | 0.153 | 0.92 | 100 |
| 53.3 | 0.20 | 8 | 5 | 40 | widespread | 64 | 144 | 10.9 | 4.2 | 0.222 | 0.242 | 0.239 | 1.01 | 100 |
| 53.3 | 0.54 | 12 | 5 | 20 | widespread | 104 | 966 | 8.8 | 17.0 | 0.144 | 0.167 | 0.167 | 1.00 | 100 |
| 53.3 | 0.54 | 5 | 5 | 40 | widespread | 59 | 152 | 10.1 | 4.7 | 0.221 | 0.241 | 0.253 | 0.95 | 100 |
| 20.0 | 0.54 | 8 | 5 | 40 | widespread | 29 | 96 | 13.2 | 14.3 | 0.217 | 0.241 | 0.227 | 1.06 | 100 |
| 53.3 | 0.20 | 12 | 5 | 10 | centred | 88 | 340 | 9.3 | 7.2 | 0.176 | 0.191 | 0.156 | 1.23 | 100 |

**Figure S1:**
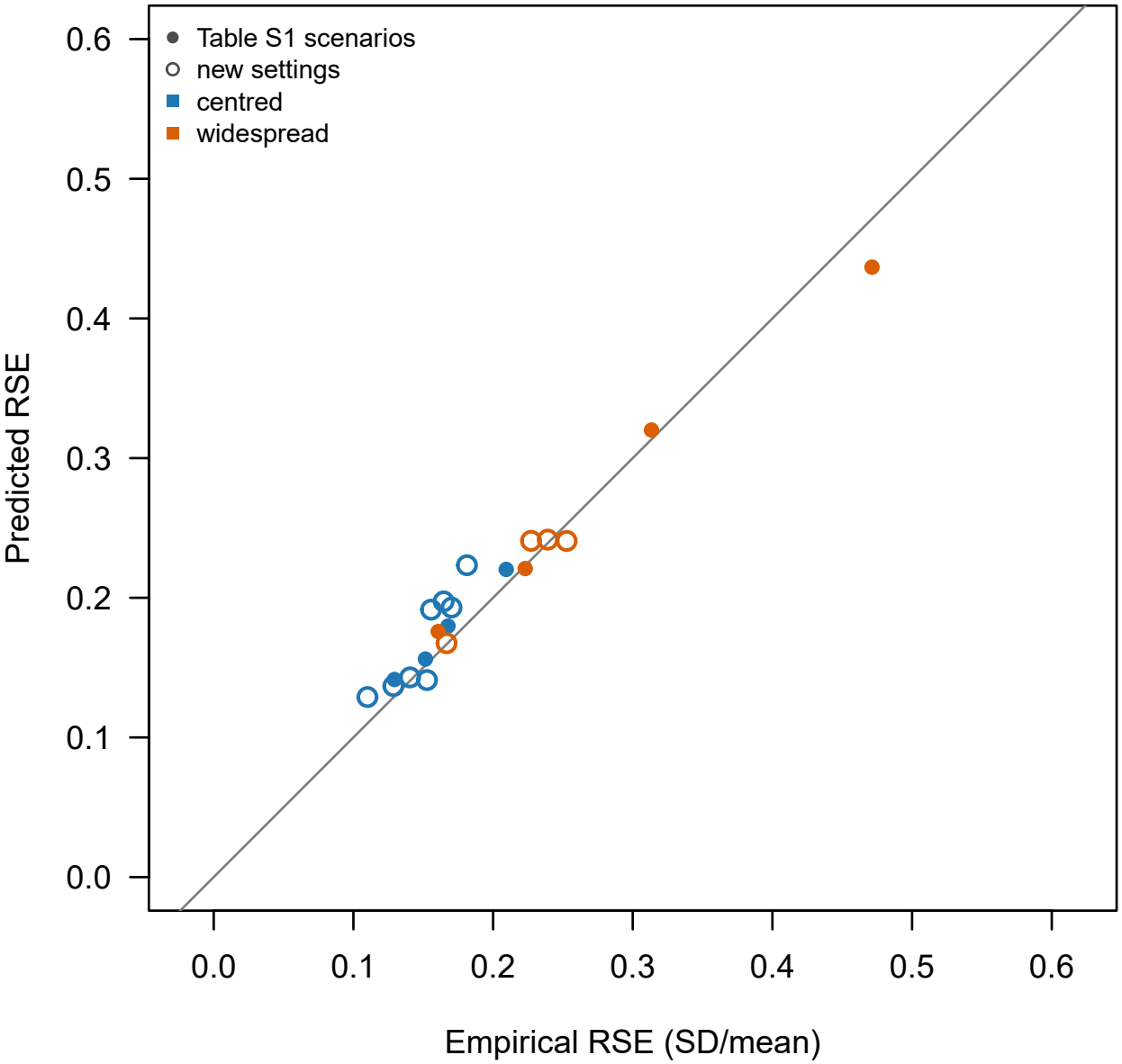
Predicted and empirical RSE of 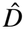 for 20 settings (Table S2): the uniform-AC scenarios of Table S1 (filled) and twelve further settings (open), with centred (blue) and widespread (orange) deployment; the line of equality is grey. Empirical RSE is the SD/mean of 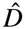 over replicates; predicted RSE is from main text Eq. 10.

## Appendix S5. Banff grizzly bear example: further results

### Study area and data

The camera and collar data of Whittington et al. (2025a,b) come from several protected areas and adjoining lands in the Canadian Rocky Mountains, not from Banff National Park alone: the region includes Banff, Yoho and Kootenay National Parks and the Ya Ha Tinda area.We used a single mask of 4-km pixels covering 35,120 km^2^ that includes all cameras and the telemetry fixes, so the estimates are average densities over this region and are not specific to any one park. Whittington et al. (2025a) modelled density as a function of landscape covariates and reported densities for individual areas; we did not reproduce those regional estimates: our attempts did not reconcile with theirs, and regional estimates based on few cues are unreliable. Our estimates should therefore not be compared directly with their estimates for Banff National Park alone or for their ‘study’ area, which covers a different extent (about 10,900 km^2^ of the four regions).

The 4-km pixel is not small relative to the spatial scale of detection (*σ* for females under the negative exponential function was 3.6 km). Refitting the HEX model with sex and rub tree effects and a single density, with each pixel subdivided into four 2-km cells, changed the density estimate by less than 0.1% (12.90 against 12.91 bears per 1000 km^2^).

Cues were photographic events of bears at cameras (not occasion-level detections). A collared bear was marked only on occasions when its collar was working. We used data from 2012–2016; in later years there was at most one collared bear and none was detected at a camera.

### Detection models and densities

We fitted eight models: negative exponential (HEX) and half-normal (HHN) detection functions, each with *λ*_0_ and *σ* differing between the sexes (‘sex’), *λ*_0_ depending on the presence of a rub tree at the camera (‘rub tree’), both, or neither. Each model was fitted with a separate density for each year and with a single density for all years; detection parameters were shared across years, and all models included the sex classes, so that the likelihoods are of the same form. The population was assumed to be 59% female (in secr the fixed value is the proportion of males, 0.41), the value used in the analysis of Whittington et al. (2025a); their text gives the percentage as 41% female, which is a typographical error. For comparison by AIC, the models with a single density were each re-evaluated at their estimates with the variance inflation factors (*ĉ*) of the HEX model with sex and rub tree effects, as described in the main text. The same values were used for all eight models, so that the AIC values, including those for models with different detection functions, are on a common scale. They were 7.35 (unmarked cues), 1 (unidentified marked cues) and 5.34 (camera pattern). Estimates of density were similar across the eight models (Table S1); the detection model with the least support (no sex or rub tree effect) gave the highest values. Because a single density for all years was preferred to year-specific densities (see below), the last column of the table gives the density from each model fitted with the same density in every year; these ranged from 12.5 (HHN, sex and rub tree) to 14.5 (HEX, no sex or rub tree) bears per 1000 km^2^. Model comparison strongly supported both a sex effect and a rub tree effect under each detection function, and the negative exponential (HEX) function was strongly preferred to the half-normal (HHN) (Table S2).

**Table S1:**
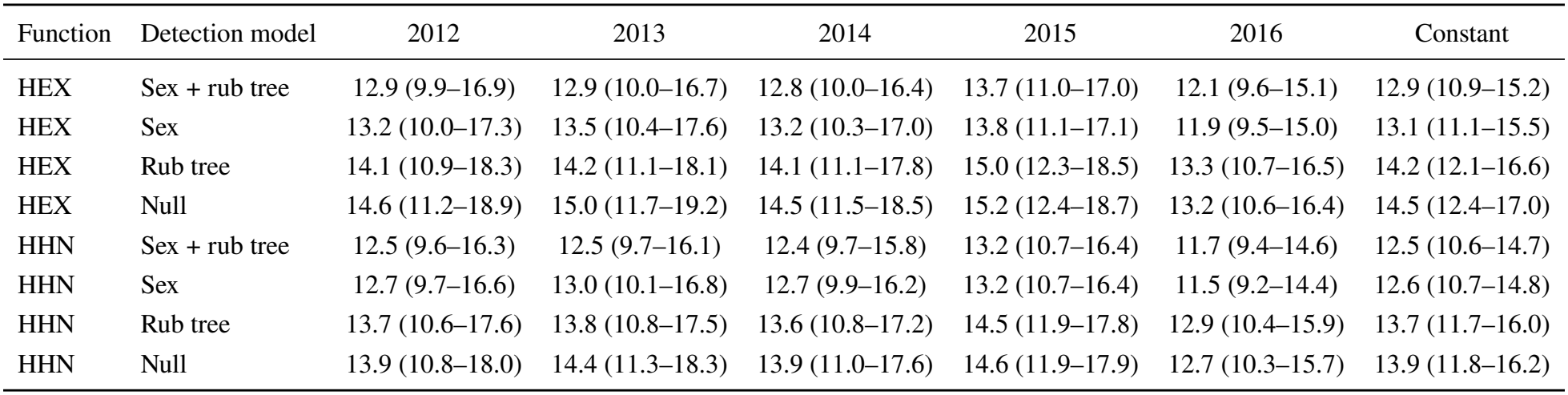
Estimated density of grizzly bears (bears per 1000 km^2^, 95% CI) for eight detection models fitted to the Banff data. Estimates for each year are from models in which density differed among years; the last column is from models with the same density in every year. Detection parameters were shared across years and the population was assumed to be 59% female.

**Table S2:** Comparison of the eight detection models by AIC, for models with the same density in every year. *ĉ* was set to its value for the HEX model with sex and rub tree effects for all eight models, and ΔAIC is relative to the best model of the eight. *K* is the number of parameters.

| Function | Detection model | *K* | ΔAIC |
|---|---|---|---|
| HEX | Sex + rub tree | 6 | 0 |
| HEX | Sex | 5 | 74 |
| HEX | Rub tree | 4 | 878 |
| HEX | Null | 3 | 953 |
| HHN | Sex + rub tree | 6 | 1256 |
| HHN | Sex | 5 | 1327 |
| HHN | Rub tree | 4 | 2853 |
| HHN | Null | 3 | 2923 |

### Detection parameters

Table S3 gives the coefficients of the models with sex and rub tree effects. Under HHN, *λ*_0_ for a female at a camera without a rub tree was 0.074, and 0.137 with a rub tree (males 0.049 and 0.090), with *σ* of 6.2 km for females and 10.8 km for males. The rub tree effect was a factor of about 1.9 under both functions. The estimates of *σ* are dominated by the telemetry fixes; their standard errors are very small (about 1% on the log scale), and a camera covariate on *σ* could not be assessed (a rub tree term on *σ* was estimated with a coefficient of 0.06, SE 0.10, in an earlier single-year fit, with no change in density).

Detection was assumed to be constant across years. In the HEX model with sex and rub tree effects and a single density, allowing *λ*_0_ to vary among years did not improve the model (ΔAIC = 2.7, with a common *ĉ*), and nor did allowing the rub tree effect to vary among years (ΔAIC = 2.5). Allowing *λ*_0_ to decline log-linearly over the occasions within a year did improve the model (ΔAIC = 18.9 relative to the model without a trend; slope −0.093 per occasion, SE 0.020, equivalent to a fall by a factor of about 2.5 from the first to the last of the 11 occasions). The slope did not differ between cameras with and without a rub tree (ΔAIC = 2.0 for the interaction), and the density estimate changed little (13.1, 95% CI 11.1–15.5, compared with 12.9 per 1000 km^2^).

**Table S3:** Coefficients (log scale, SE) of the models with sex and rub tree effects. *λ*_0_ and *σ* are for females at cameras without a rub tree (units: occasion^−1^ and m); the other rows are differences on the log scale. *D* is density for 2012 (per m^2^; 1 per 1000 km^2^ = 10^−9^), and the year rows are differences from 2012.

|  | HEX |  | HHN |  |
| Coefficient | Estimate | SE | Estimate | SE |
|---|---|---|---|---|
| log *D* (2012) | −8.955 | 0.138 | −8.989 | 0.136 |
| Year 2013 | −0.002 | 0.161 | 0.002 | 0.158 |
| Year 2014 | −0.005 | 0.158 | −0.006 | 0.155 |
| Year 2015 | 0.059 | 0.146 | 0.057 | 0.144 |
| Year 2016 | −0.068 | 0.147 | −0.065 | 0.145 |
| log *λ*<sub>0</sub> | −1.554 | 0.102 | −2.609 | 0.101 |
| *λ*<sub>0</sub>, male | −0.431 | 0.151 | −0.418 | 0.148 |
| *λ*<sub>0</sub>, rub tree | 0.637 | 0.072 | 0.621 | 0.071 |
| log *σ* | 8.177 | 0.011 | 8.737 | 0.008 |
| *σ*, male | 0.582 | 0.020 | 0.553 | 0.015 |

### Variation of detection with sex is not compensatory

For a negative exponential hazard *λ*_0_ exp(−*d*/*σ*), as for the half-normal hazard, the integral of the hazard over the plane is *a*_0_ = 2*πλ*_0_*σ*^2^. If differences between the sexes were compensatory (Efford and Mowat 2014), *a*_0_ would be the same for males and females and a male would produce no more cues than a female. In the HEX model with sex and rub tree effects, 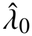 was 0.65 times as large in males as in females and 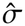 was 1.79 times as large, so *a*_0_ was 2.08 times greater in males (95% CI 1.56–2.77, from the SE of 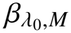 + 2*β*_*σ,M*_). The expected number of cues per animal for unit density (summed over cameras, occasions and the mask) was 46.3 for a female and 96.4 for a male, per 1000 km^2^ in 2015, in the same ratio. At the assumed 59% females the mean was 66.8, which with 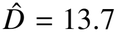 gives 915 expected cues, close to the 910 observed.

### Constant, trending and year-specific density

Using the HEX model with sex and rub tree effects and *ĉ* fixed at its value for the year-specific model, a model with the same density in each year (6 parameters) was preferred to a log-linear trend (7 parameters, ΔAIC 1.9) and to year-specific densities (10 parameters, ΔAIC 6.9). The trend was small (slope −0.0096 per year on the log scale, SE 0.031). Constant density was 12.9 bears per 1000 km^2^ (95% CI 10.9–15.2). Density was not modelled as a function of covariates, so the example does not address spatial variation in density among the areas covered by the mask.

### Sensitivity to the percentage of females

Because males produce about twice the cues of females, the assumed percentage of females in the population affects density (main text Fig. 2). Table S4 gives the values plotted there. Estimating the percentage from the collared bears (68% female) gave a constant density of 13.9 (11.4–16.8). With this estimated percentage annual densities were 13.9, 13.8, 13.8, 14.7 and 13.0 per 1000 km^2^ for 2012–2016 (HEX, sex and rub tree effects). The detection parameters were almost unchanged by the percentage assumed.

**Table S4:** Constant density of grizzly bears (HEX, sex and rub tree effects on detection) for a range of fixed values of the percentage of females in the population. Density in bears per 1000 km^2^; *ĉ* is the variance inflation factor of the unmarked cues.

| % female | $\hat{D}$ | 95% CI | $\hat{c}$ |
|---|---|---|---|
| 50 | 12.09 | 10.16–14.39 | 7.55 |
| 52 | 12.26 | 10.33–14.56 | 7.51 |
| 54 | 12.44 | 10.50–14.74 | 7.46 |
| 56 | 12.62 | 10.67–14.93 | 7.42 |
| 58 | 12.81 | 10.85–15.13 | 7.37 |
| 59 | 12.91 | 10.94–15.23 | 7.35 |
| 60 | 13.00 | 11.03–15.33 | 7.32 |
| 62 | 13.20 | 11.22–15.54 | 7.28 |
| 64 | 13.41 | 11.41–15.76 | 7.23 |
| 66 | 13.62 | 11.60–15.99 | 7.17 |

### Cautions

- The unmarked cue total is much more variable than a Poisson count (analytic *ĉ* about 7), because the cues of an animal are concentrated at nearby cameras. The analytic *ĉ* is a prediction from the fitted model and allows for this clumping of cues within animals, but not for differences among cameras. In simulation with strong unmodelled variation among cameras, intervals for the detection coefficients (*λ*_0_, the rub tree effect) were too narrow (coverage 53–77% for nominal 95%); the effect on intervals for density was not tested. The intervals for detection parameters, and the AIC differences among detection models, may therefore be optimistic.
- The cue was a photographic event. Counting occasion-level detections (as in Whittington et al. 2025a), or treating the data as binary, gives lower densities in the same data; we do not report those fits here.
- Our estimate for 2015 (about 13.7 per 1000 km^2^, 95% CI 11.0–17.0) is not directly comparable with the 10.1 (8.3–12.1) reported by Whittington et al. (2025a: Appendix S1, Table S4) for Banff National Park in 2015, because of differences in the area, the cue definition, the covariates, their single model of density across the years 2012–2023 and the treatment of the collared animals’ cues in the likelihood (our likelihood removes them from the pooled counts; theirs does not). We did not determine how much each contributes.
- The models in Table S1 assumed detection to be constant within a year (May–September). Previously, Whittington et al. (2018) found strong seasonal variation in *λ*_0_ for camera data, differing between the sexes, whereas Whittington and Sawaya (2015) found less consistent variation among occasions in DNA hair-sampling data. In this study unmarked events per camera-day were highest in June and fell by a factor of about 2.4 by September (2012–2016 combined). The collared bears’ data were also unevenly spread over the year: June, the month with the highest rate, contained 22% of all occasions on which a collar was working but only 16% of all camera-days. Fitting a log-linear trend in *λ*_0_ over occasions (above) raised the estimate by 1.5%, small relative to the confidence intervals. The trend is common to both sexes and is estimated from the identified cues of the collared bears, so it does not capture sex-specific seasonal curves.

## Acknowledgment

We used Sonnet 5.5 (Anthropic), through Claude Code, to help build the data files, fit the models and prepare the tables and figure for this appendix, and to draft the text.

